# PCTE-Bench provides an experimental reference for evaluating plant cell-type annotations

**DOI:** 10.64898/2026.12.12.773536

**Authors:** Khan A. Yawar, Stanton Martin, Miaomiao Li, Paul E. Abraham, David J. Weston, Gerald A. Tuskan, Xiaohan Yang

## Abstract

Interpreting a plant single-cell gene expression atlas requires assigning cell-type identities to its cells. Computational annotation methods are often evaluated by comparing their predicted cell-type labels with existing annotations from the same atlases used to develop or train them. Reusing these atlases for evaluation can introduce circularity, inflating apparent accuracy without establishing whether the predicted identities are biologically correct. Decades of wet-lab experiments, including RNA in-situ hybridization, promoter-reporter fusions, protein fusions, and immunolocalization, provide an independent reference, but these results are dispersed across thousands of papers. To address this issue, we developed PCTE-Bench, a versioned reference of 4,077 experimental evidence records covering 1,418 genes from 979 open-access papers. Each record links the observation to a genome identifier, one or more Plant Ontology terms, and the source paper. We used PCTE-Bench to evaluate 192 annotations of 12 root single-cell or single-nucleus datasets. Across six *Arabidopsis* datasets, pretrained plant annotators, classical label transfer, marker-based annotation, and published cell-type labels showed similar agreement with the reference. Agreement was higher for known cell-type marker genes than for other genes (mean agreement scores of 0.81 vs. 0.55 on a 0-1 rank scale, where 0.5 is expected by chance), and for in-situ hybridization evidence than for promoter-reporter evidence. PCTE-Bench provides a framework for evaluating cell-type annotations against independent experimental evidence, complementing benchmarks based on existing atlas labels. These comparisons may inform the development of predictive cellular models and cell biodesign.

## 1 INTRODUCTION

Determining where a gene is expressed provides a foundation for understanding its biological function. In plants, decades of experimental work have established spatial patterns of gene activity using RNA in-situ hybridization (Gramma and Wahl 2023), promoter fusions to β-glucuronidase (GUS) (Jefferson et al. 1987), fluorescent proteins (Niedz et al. 1995), protein tagging (Lu et al. 2020), and immunolocalization (Friml et al. 2003). Together with transcriptomic maps of sorted cell populations (Birnbaum et al. 2003; Brady et al. 2007), these studies have linked individual genes to specific cell types and tissues, providing evidence used to identify cellular populations. Much of this knowledge, however, remains distributed across individual publications, figures, and supplementary datasets. Differences in gene identifiers, anatomical terminology, and experimental methods further complicate its reuse. Consequently, the accumulated experimental literature is difficult to consult systematically when interpreting new expression datasets or evaluating the cell identities assigned to them.

Single-cell RNA sequencing (scRNA-seq) has extended the study of plant gene expression from selected genes and cell populations to transcriptomic surveys of the cell populations of an organ (Rhee et al. 2019; Ryu et al. 2019; Islam et al. 2024; Li et al. 2026). Root single-cell expression atlases are now available for Arabidopsis (Denyer et al. 2019; Jean-Baptiste et al. 2019; Zhang et al. 2019; Shahan et al. 2022), rice (Liu et al. 2021; Wang et al. 2021; Zhang et al. 2021), and maize (Ortiz-Ramirez et al. 2021; Li et al. 2022), and resources such as scPlantDB (He et al. 2024) bring these datasets together for broader use. Interpreting these atlases requires connecting expression profiles to biological cell identities. This annotation commonly begins with cell-type marker genes, whose expression is enriched in or largely restricted to specific cell types or tissue layers; these markers are distinct from genetic markers used in linkage mapping and association studies. Researchers draw on curated databases (Xu et al. 2026) and published experimental datasets (Chen et al. 2021; Jin et al. 2022; Xu et al. 2022) to assign identities to expression clusters. Once annotated, atlases also provide reference labels for computational methods, including classical label transfer approaches, which assign identities through expression similarity to a reference dataset, and pretrained deep-learning cell-type annotation models (Cao et al. 2025; Zeng and Yang 2025; Lu et al. 2026). The interpretation of new datasets therefore depends both on the annotation method and on the evidence supporting the reference labels.

Computational annotation methods are often evaluated by comparing their predictions with the labels assigned by a dataset’s authors (Abdelaal et al. 2019). Such comparisons establish how closely a method reproduces existing annotations, but they do not independently establish whether the resulting cell identities agree with experimental observations. This distinction becomes particularly important when an atlas used for evaluation also contributed to model training or method development, because agreement may partly reflect prior exposure to the evaluated data (Kedzierska et al. 2025). A related concern arises when marker genes used to assign cell identities are subsequently used to validate those assignments: recovering the expected patterns provides limited evidence beyond the original annotation criteria. Moreover, marker specificity can vary across species, complicating the transfer of identities between atlases (Kajala et al. 2021; Guillotin et al. 2023; Chau et al. 2025). These limitations motivate complementary evaluations that connect annotated expression profiles to evidence beyond the labels and markers used to construct them, consistent with the broader efforts to improve annotation reliability (Grones et al. 2024; Haghani et al. 2026).

Published localization experiments offer one such source of evidence because their observations are generated separately from the clustering and annotation of single-cell datasets. They allow a complementary question to be asked: does expression in cells assigned a particular identity agree with experimental observations of the same gene in the corresponding cell type or tissue? Answering this question requires attention to what each experiment measures. RNA in-situ hybridization detects transcripts, promoter-reporter constructs report activity associated with the included regulatory sequences, and protein fusions and immunolocalization reveal protein distributions. These observations can support assessments of cell-type annotation, but they should not be treated as interchangeable measurements of transcript abundance. Their interpretation also depends on anatomical resolution and experimental context. A useful reference must therefore preserve the assay, the reported cell type or tissue, and the source supporting each observation. Provenance is also necessary to assess potential overlap with information available during model development. Evidence published after a documented training-data cutoff can support evaluation on later observations, although publication date alone cannot establish that the underlying biological information was absent from training.

Here, we present PCTE-Bench, a versioned reference that organizes published experimental evidence of plant gene localization for the evaluation of annotated single-cell expression datasets. Each record captures the reported presence or absence of expression for a gene in a specified cell type or tissue, together with the assay, source publication, and supporting figure or table. By linking these observations to genome identifiers and Plant Ontology terms, PCTE-Bench enables systematic comparisons between experimental localization evidence and labeled single-cell expression profiles. We use this framework and reference to compare pretrained plant annotators, classical label transfer, marker-based annotation, and published cell-type labels, and to examine how agreement varies with prior marker knowledge, assay type, spatial resolution, and cell identity. These analyses assess agreement within the coverage and resolution of the available experimental evidence, providing a reproducible complement to benchmarks based on existing atlas labels.

## 2 MATERIALS AND METHODS

### 2.1 Literature screening and localization extraction

We used the PubMed Central Open Access collection, listed on October 5, 2026, which contained 9,230,596 articles. Sequential exclusions removed articles without plant content (6,813,746), non-research articles (1,849,639), articles without a full-text body (37,387), and unreadable articles (133), leaving 529,691 plant-specific research articles for screening. Screening retained 22,642 articles that mentioned a localization method near a cell-type term and were not predominantly concerned with animals. An earlier pilot search of Arabidopsis, rice, maize, and tomato yielded 8,836 records, of which a large language model (LLM; Qwen3.8-27B) selected 4,970 as likely to contain cell-type-resolved experimental evidence. Combining the two searches yielded 22,837 unique papers for evidence extraction. Preprints were excluded as evidence (evidence grade U in the Supplementary Methods).

We used Qwen3.8-27B to extract localization evidence from the full text and, when available, supplementary text. We ran the model with 16-bit floating-point inference in vLLM 0.30 at temperature 0 (deterministic decoding) and required a fixed record format (constrained schema; Supplementary Methods). Extracted fields included the gene, cell type, species, assay, and construct. Each record also noted whether the study reported presence, enrichment, absence, or depletion, how the study identified the cell type, the spatial resolution, the figures and panels, and a verbatim supporting sentence. We applied four automated checks for source-consistency: 1) whether the supporting sentence appeared verbatim in the cited passage, 2) whether the genes appeared in the sentence, passage, or article, 3) whether the article used the cell-type wording or a defined abbreviation, and 4) whether the source named the species, constructs, and methods. We used versioned rules to assign evidence grades based on these checks, the assay class, how the study identified the cell type, and the spatial resolution. Records were merged into entries defined by publication, gene, cell type, and presence or absence. Hereafter, each merged gene-cell-type localization entry from a single publication is referred to as an evidence record. A verbatim match verifies where the supporting sentence came from. It does not establish biological interpretation, which requires a separate evaluation.

### 2.2 Gene identifiers and ontology mapping

Gene names were mapped to genome identifiers using Ensembl Plants release 63, TAIR aliases, MaizeGDB B73 v5 with cross-references to v3 and v4, Oryzabase, the Sol Genomics Network ITAG4.1 annotation, and UniProtKB. Release r2 also accepted genome identifiers reported in the source paper. Eligibility required a genome identifier even when a UniProt accession was available. Cell-type phrases were mapped to Plant Ontology terms (Cooper et al. 2013) using a curated phrase table and rules for modifiers and phrases of the form “X of Y”. Terms were classified as cells, tissues, or organs, and ontology distances were tabulated for scoring.

### 2.3 Reference eligibility and release management

We applied seven eligibility checks to Grade A evidence records in a fixed order and recorded the first failed check as the reason for exclusion (Supplementary Table 1; Supplementary Data 1). Eligible evidence required: 1) plant evidence with a source-matched sentence, no retraction, and taxonomy resolved to genus or below, 2) a genome identifier, 3) a Plant Ontology (Cooper et al. 2013) term classified as a cell or a tissue, or one of eight further anatomical terms accepted by name (pollen, microspore, stele, root stele, trichome, leaf trichome, suspensor, and hydathode), 4) a report of presence or absence that matched the supporting sentence, 5) no merged record flagged for ectopic or transient expression, reporter-tool use, subcellular localization, mutant background, or a promoter fragment, 6) clear assignment of each gene in lists linked by “respectively”, and 7) a cited figure or table. When an evidence record mapped to multiple Plant Ontology terms, each term received a separate entry. The 4,077 distinct evidence records yielded 4,148 entries. Each dated release preserves a fixed copy of the key and records checksums (digital fingerprints that verify file integrity) for the key and its inputs. Two releases are used here: r1-2026, the first frozen version of the key (22 October 2026; 3,383 evidence records), and r2-2026-11, the version used for the main analyses (2 November 2026; 4,077 evidence records), which retains every r1 evidence record and adds 694. Results refer to release r2 unless stated otherwise. We included supporting sentences from CC BY or CC0 papers and retained publication and figure references for records from other papers.

### 2.4 Transcriptomic datasets and annotation methods

We obtained nine root datasets with raw counts and cell-type labels from scPlantDB (He et al. 2024). We obtained three datasets published in 2025 from the Gene Expression Omnibus under accessions GSE262840, GSE261441, and GSE251706. Only wild-type samples from GSE262840 and GSE251706 and root cells from the scPlantDB rice seedling dataset were included (Supplementary Table 2). scPlantAnnotate (Lu et al. 2026) and scPlantLLM (Cao et al. 2025) used author-released Arabidopsis, rice, and maize models. Classical label transfer used other annotated datasets of the same species as references (excluding the target dataset) to project labels by expression similarity using centroid correlation, k-nearest neighbors (k = 15), or logistic regression on the top 50 principal components of variable genes. Marker-based annotation identified cell types by selecting the annotation with the highest enrichment of PlantscRNAdb (Chen et al. 2021) cell-type marker genes, which are genes exhibiting cell-type-enriched expression patterns. Cross-species mapping used one-to-one Ensembl Compara orthologs and PLAZA Monocots 5.0 best hits. All ten model runs checked with a second random seed returned identical labels. We counted each method-dataset combination once.

### 2.5 Experimental agreement scores and controls

For each label with at least 20 cells, we summed the raw read counts across all cells assigned that label. We scaled each pooled profile to counts per million (CPM) and transformed the values using ln(1 + CPM). A dataset thus yields K pooled profiles, and x(g,k) denotes the expression of gene g in profile k. Labels were mapped to Plant Ontology (Cooper et al. 2013) terms using the released mapping table (Supplementary Data 2). Intuitively, for each gene experimentally localized to a target cell type, the rank score measures the fraction of other cell-type profiles in the dataset that express the gene at a lower level, so 1.0 indicates highest expression in the expected cell type and 0.5 indicates chance agreement. Formally, for a gene g that the key links to the term assigned to profile c, we compared expression in c with expression in the other K − 1 profiles of the dataset; a lower value in another profile counted as 1 and a tie counted as 0.5: S(g,c) = [number of other profiles with x(g,k) < x(g,c) + 0.5 × number with x(g,k) = x(g,c)] / (K − 1). All other profiles of the dataset served as comparators, including those whose label could not be mapped to an ontology term. A rank score of 1 means that the gene had higher expression in the expected profile than in every other profile. This is a normalized pairwise rank statistic related to the Mann-Whitney U statistic (Mann and Whitney 1947) and can be interpreted as an AUC-style comparison with one target profile and all other profiles as comparators (Hanley and McNeil 1982). The statistic compares pooled cluster profiles and differs from cell-level marker-ranking statistics used in Scanpy or Seurat (Wolf et al. 2018; Hao et al. 2024). The score of a labeled profile, A(c), is a weighted average of its key genes’ rank scores. Genes reported present in the labeled cell type receive weight 1. Additional genes reported present in a directly related Plant Ontology (Cooper et al. 2013) term receive weight 0.5. For genes reported absent from the labeled cell type, we use one minus the rank score with weight 1, so that lower expression increases agreement. In symbols, A(c) = Σ w × v / Σ w, where v is S(g,c) or, for absence evidence records, 1 − S(g,c), and w is the weight. Each gene was counted once, even when several evidence records reported the same gene in the same cell type. A profile was scored only when at least three genes with a presence evidence record were available. When the labeled term had fewer than three such genes, we used its parent term if the parent had at least three such genes and more than the labeled term. The annotation score is the simple average of A(c) over the scored profiles.

The nominal random-label expectation is 0.5. To generate an annotation-specific control distribution, we shuffled cell-type labels among the pooled profiles 200 times (a permutation test) and recomputed the agreement score after each shuffle to test whether observed agreement exceeds random label assignment. We calculated the one-sided p-value as (1 + b) / 201, where b is the number of shuffles with scores at least as high as the score for the observed labels. Annotations with p<0.05 are reported as exceeding the random-label control. Following benchmarking principles (Weber et al. 2019), we assessed responsiveness by swapping pairs of labels and by progressively corrupting cell labels. Agreement with published cell-type labels was evaluated separately as the fraction of cells assigned the corresponding identity.

### 2.6 Evidence strata and statistical analysis

Marker-known evidence records were defined as gene-cell-type pairs already listed among high-confidence PlantscRNAdb cell-type markers (Chen et al. 2021) for the same or a directly related Plant Ontology term (Cooper et al. 2013), whereas all other experimentally localized pairs were classified as marker-independent. In cross-species analyses, an evidence record was considered source-supported if the gene had an ortholog represented by a marker or key evidence record in the source species. This definition uses documented source-species evidence. The analyses did not verify exposure during model training. We also grouped the evidence by assay, spatial resolution, cell type, and publication year. For each dividing year, we compared evidence records published before that year with evidence records published in that year or later. Marker status and publication period are assigned to individual evidence records, so a gene can appear in both groups of a comparison. We report how many genes appear in both groups and repeat the comparisons after excluding the shared genes. We used gene-averaged scores for group comparisons and obtained confidence intervals from 2,000 bootstrap resamples (repeatedly resampling genes with replacement) (or papers, where specified). We report two-sided p-values. Marker-status, ortholog-support, and temporal comparisons, perturbation controls, and classical methods were specified in a dated project log before scoring. Comparisons by assay, spatial resolution, and cell type were exploratory. No multiple-comparison correction was applied. The comparisons by annotation category for marker status and ortholog support pool the scPlantDB datasets. The overall estimates and Supplementary Table 3 use all six Arabidopsis datasets and assign each gene to one cell type for aggregation. We rescored all 192 annotations under 13 alternative settings (Supplementary Data 3), and confirmed that the default settings reproduced the reported scores.

### 2.7 Software and reproducibility

Agreement scores were computed with the PCTE-Bench Python package, pctebench (version 0.3.5); the code repository (Code availability) contains version 0.3.6, which has the same scoring code. Qwen3.8-27B, used to screen the pilot search and to extract localization statements, ran on NVIDIA A40 GPUs, and scPlantAnnotate and scPlantLLM ran on NVIDIA V100S GPUs. Each key release was frozen together with the descriptions of the annotation runs, the score files, and the summary tables, and we repeated scoring from these frozen files in a clean environment.

## 3 RESULTS

### 3.1 A versioned reference assembles localization evidence from 979 papers

We screened the PubMed Central Open Access collection for plant studies reporting gene localization (Figure 1). Among 9,230,596 articles, 529,691 were readable plant research articles with full-text bodies and 22,642 met the localization-method and cell-type screening criteria. We used an LLM to extract evidence from 22,837 papers, including those from an earlier pilot search. The extraction yielded 210,310 cellular or tissue-specific localization statements with supporting sentences. For 99.3% of statements, the supporting sentence matched the source text verbatim. Deterministic rules assigned evidence grades; grade A required a direct observation in the study’s own plant tissue using an eligible localization assay. Constitutive overexpression, transient expression, secondary citations, and computational inference were assigned lower grades. Merging observations by publication, gene, cell type, and presence or absence yielded 10,270 Grade A evidence records from 1,796 papers.

**Figure 1.**
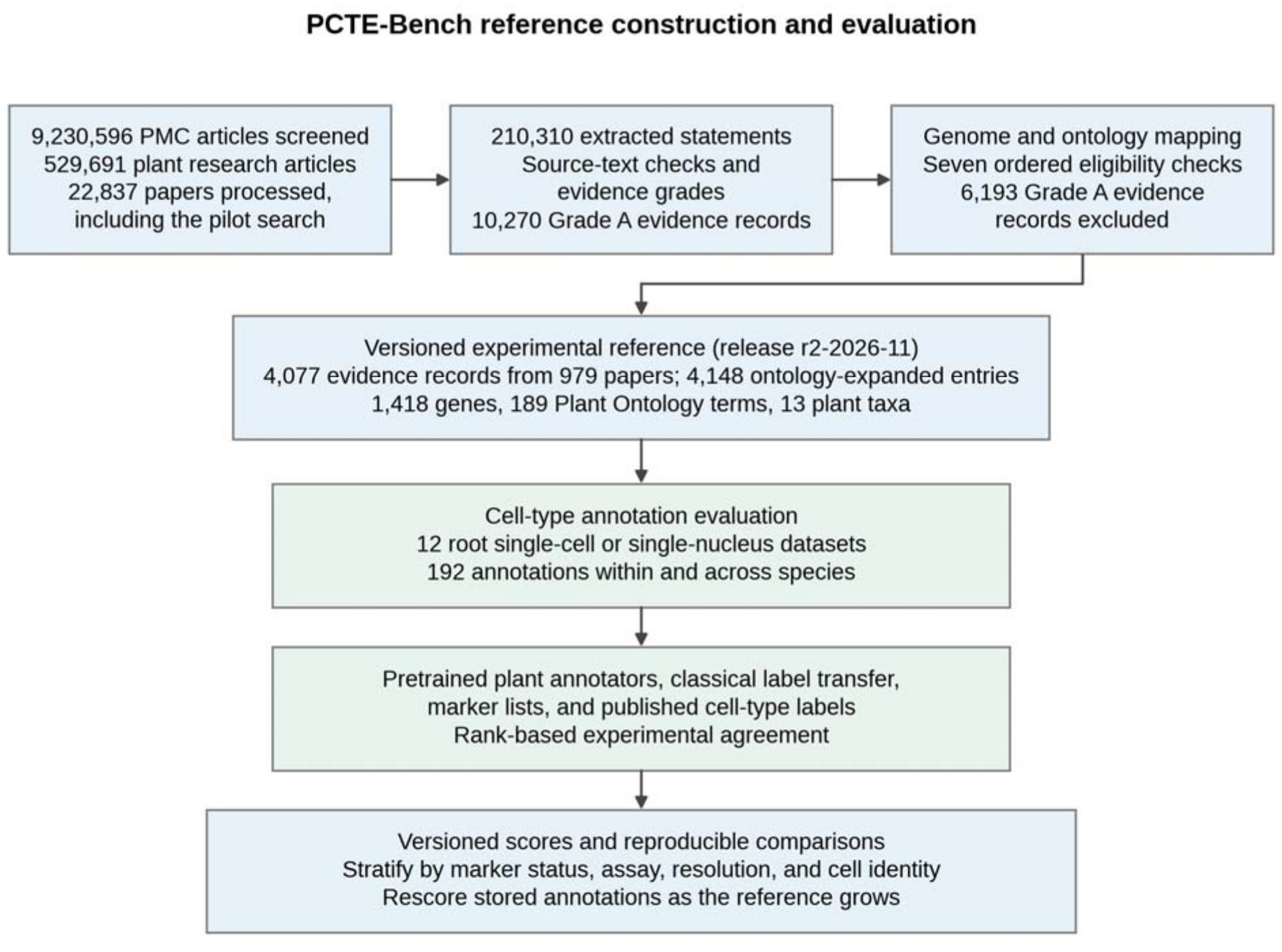
Overview of PCTE-Bench construction and evaluation. Localization statements extracted from plant research papers undergo source-text verification, evidence grading, identifier mapping, and seven eligibility checks. Release r2-2026-11 contains 4,077 evidence records for 1,418 genes from 979 papers, covering 13 plant taxa and 189 Plant Ontology terms. The reference supports evaluation of 192 annotations across 12 root single-cell or single-nucleus datasets. Stored annotations can be rescored when the reference is updated.

To construct the reference (hereafter, the key), we applied seven eligibility checks covering provenance and taxonomic resolution, genome identifiers, Plant Ontology mapping (Cooper et al. 2013), expression presence or absence, construct and experimental context, assignment of genes, and figure or table citations. Release r2-2026-11 contains 4,077 evidence records from 979 papers (Supplementary Table 4). The remaining 6,193 Grade A evidence records are listed separately with the first failed eligibility check. The most frequent reasons for exclusion were missing genome identifiers (4,201 evidence records) and ineligible or unmapped cell-type terms (745 evidence records, Supplementary Table 1). Release r2 retained all 3,383 evidence records from release r1 and added 694.

The key reflects the distribution of published localization research (Figure 2) and covers 1,418 genes, 189 cell-type or tissue terms, and 13 taxa. Mapping an evidence record to more than one Plant Ontology term (Cooper et al. 2013) creates one entry per term. The 4,077 distinct evidence records therefore yield 4,148 entries. Arabidopsis contributes 3,240 entries (78%), followed by rice (447), maize (240), and tomato (104). Roots account for 40% of entries, followed by flowers, leaves, and seeds. Promoter-GUS reporters support 1,336 entries, fluorescent promoter reporters 1,273, protein fusions 876, in-situ hybridization 790, and immunolocalization 125. Protein-level evidence is the sole support for 840 entries (20%). More than one assay can support an entry. Most entries resolve expression to a cell layer (87%), and 263 resolve expression to individual cells. Reported absence accounts for only 113 entries (2.7%). Most genes are represented by a single paper (1,234 of 1,418), and 19 were represented by at least five papers. Publications span 1997-2026, with 1,335 evidence records originating from papers published in 2023 or later.

**Figure 2.**
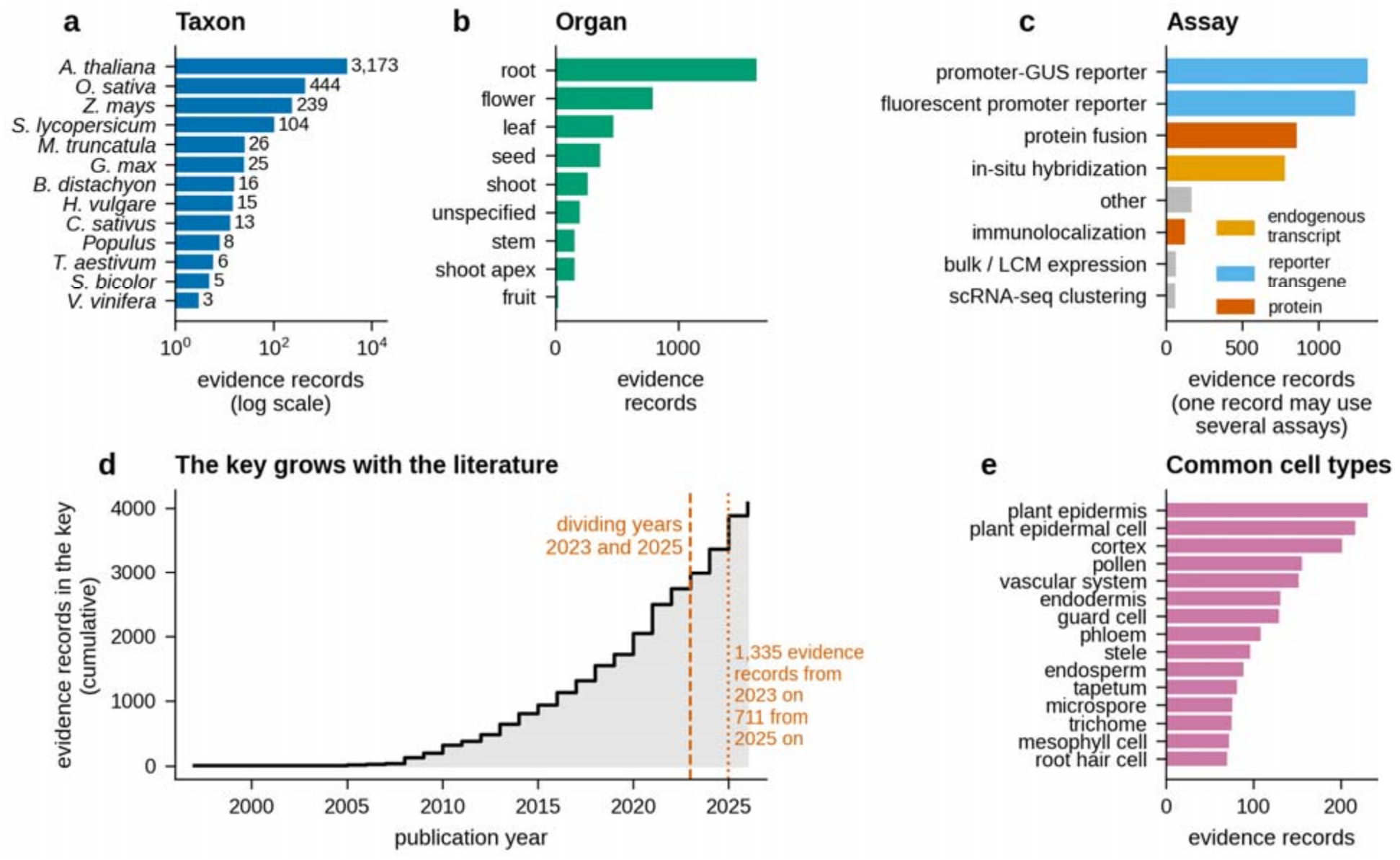
Composition of the experimental localization reference. (**a**) Distinct evidence records by taxon, comprising 12 species and the genus Populus. (**b**) Evidence records by organ. (**c**) Assays supporting the evidence records, with colors denoting the principal measured entity (endogenous transcript, reporter transgene, or protein). An evidence record may have multiple supporting assays, so ancillary methods may appear alongside eligible localization methods. Five evidence records are supported by single-molecule or multiplexed in-situ imaging. (**d**) Cumulative number of evidence records by publication year, with vertical lines at 2023 and 2025. (**e**) The 15 most frequent cell-type or tissue terms. An evidence record mapped to multiple terms contributes to each. Supplementary Table 4 separately reports 4,148 ontology-expanded entries.

Before we developed the seven eligibility checks, the project AI assistant compared 40 randomly sampled, unfiltered Grade A records with their source papers, and the checks target the types of error found in this preliminary assessment. The key predominantly records presence and is weighted toward Arabidopsis and root evidence.

### 3.2 Annotation approaches show similar agreement with experimental evidence

We next compared cell-type annotations with the key across 12 root datasets (Supplementary Table 2). Nine datasets were obtained from scPlantDB: four Arabidopsis (Denyer et al. 2019; Jean-Baptiste et al. 2019; Zhang et al. 2019; Shahan et al. 2022), three rice (Liu et al. 2021; Wang et al. 2021; Zhang et al. 2021), and two maize datasets (Ortiz-Ramirez et al. 2021; Li et al. 2022). Three additional datasets published in 2025 came from two Arabidopsis studies (Miller et al. 2025; Vukasinovic et al. 2025) and one rice study (Zhu et al. 2025) and were reported to be outside the training sets of the two pretrained plant annotators. Where applicable, we annotated each dataset using scPlantAnnotate (Lu et al. 2026), scPlantLLM (Cao et al. 2025), three classical label-transfer methods, or a PlantscRNAdb marker list (Chen et al. 2021). We also evaluated published cell-type labels when available. We grouped the annotations into four categories: pretrained plant annotators, classical label transfer, marker-based annotation, and published cell-type labels. The pretrained category pools scPlantLLM and scPlantAnnotate and corresponds to the category labeled “fm” in the Supplementary Data.

Experimental agreement was calculated from pooled (pseudo-bulk) expression profiles defined by their cell-type annotation labels. For a gene experimentally localized to a given cell type, the rank score measures the fraction of other pooled profiles with lower expression than the profile assigned that cell type identity, with half credit for ties. Scores are averaged over eligible genes and then over labels. A score of 1 indicates consistently higher expression in the expected profile, whereas the nominal random-label expectation is 0.5 on the unitless 0-1 rank scale. Deliberate label perturbations reduced agreement, supporting the score’s responsiveness to annotation changes (Supplementary Figure 1). We scored 192 annotations, of which 77 were classified as same-species and 115 as cross-species (Supplementary Figure 2; Supplementary Data 4). Supplementary Table 5 lists the scores of all 34 scPlantLLM annotations by training species and target dataset.

The four annotation categories showed similar agreement in Arabidopsis (Figure 3; Table 1). All 41 same-species annotations scored above their random-label controls, with unitless agreement scores ranging from 0.54 to 0.62 (0-1 scale). Across six datasets, scores for pretrained plant annotators ranged from 0.56 to 0.60, classical label-transfer scores from 0.55 to 0.60, marker-list scores from 0.57 to 0.62, and scores for published cell-type labels from 0.54 to 0.62. Mean scores were 0.579 for pretrained plant annotators, 0.578 for classical label transfer, 0.601 for the marker list, and 0.583 for published labels. The largest difference was 0.022. Score ranges overlapped, and the ordering of the categories changed with scoring choices.

**Figure 3.**
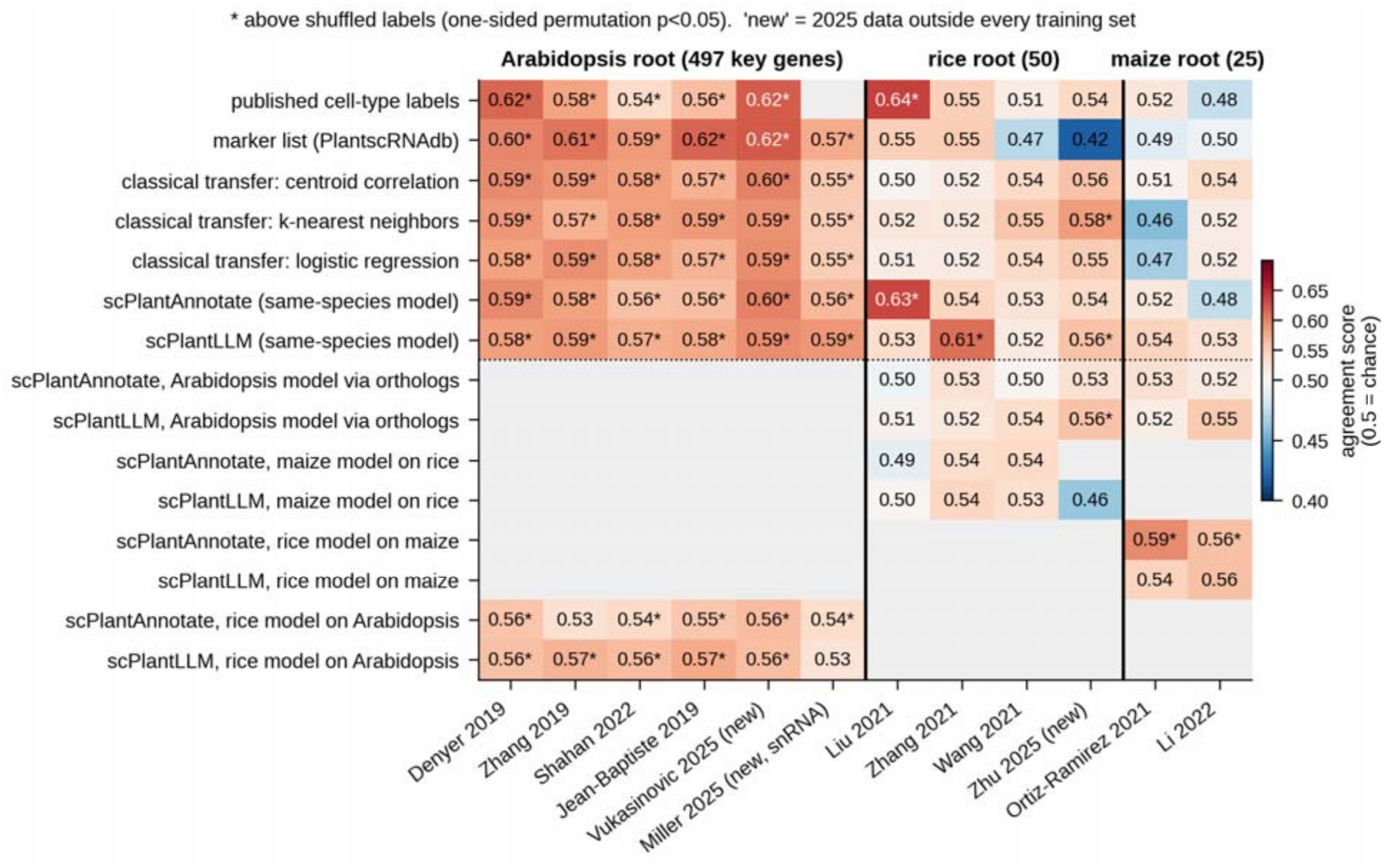
Agreement of individual annotations with the experimental reference. Rows indicate annotation methods, and columns indicate root datasets. “New” denotes datasets published in 2025 that were reported to be outside the training datasets of the evaluated pretrained plant annotators. Values are agreement scores, with a nominal chance expectation of 0.5. Asterisks mark annotations that exceeded the random-label control (200 label shuffles, one-sided p<0.05). Root-associated key gene counts are shown above each species. Rows above the dotted line are same-species evaluations, except that the marker method also uses Arabidopsis markers for rice and maize. Rows below the line apply the pretrained plant annotators across species using ortholog mappings. Gray cells mark combinations without a score in the figure. Supplementary Table 5 lists all scPlantLLM evaluations, including the maize-trained model applied to Arabidopsis.

**Table 1.** Agreement of same-species annotations with the experimental reference. Values show the observed score range, followed by the number of annotations that exceeded the random-label control. For the control, labels were shuffled 200 times, and the criterion was a one-sided p<0.05 as described in Materials and Methods. The nominal chance expectation is 0.5. The Arabidopsis atlas group includes four scPlantDB datasets used to train the pretrained plant annotators. The new dataset group includes two datasets published in 2025, one without deposited cell-type labels. The rice group includes three scPlantDB datasets and one 2025 dataset, and the maize group includes two scPlantDB datasets. The Arabidopsis-only marker list is not included as a same-species method for rice or maize. The same criterion defines the asterisks in Figure 3.

| **Annotation category** | **Arabidopsis atlas datasets** | **Arabidopsis new datasets** | **Rice** | **Maize** |
|---|---|---|---|---|
| Published cell-type labels | 0.54-0.62 (4 of 4) | 0.62 (1 of 1) | 0.51-0.64 (1 of 4) | 0.48-0.52 (0 of 2) |
| Marker list | 0.59-0.62 (4 of 4) | 0.57-0.62 (2 of 2) | — | — |
| Classical label transfer | 0.57-0.59 (12 of 12) | 0.55-0.60 (6 of 6) | 0.50-0.58 (1 of 12) | 0.46-0.54 (0 of 6) |
| Pretrained plant annotators | 0.56-0.59 (8 of 8) | 0.56-0.60 (4 of 4) | 0.52-0.63 (3 of 8) | 0.48-0.54 (0 of 4) |
| All categories | 0.54-0.62 (28 of 28) | 0.55-0.62 (13 of 13) | 0.50-0.64 (5 of 24) | 0.46-0.54 (0 of 12) |

Agreement with published cell-type labels showed a different pattern from agreement with experimental evidence (Figure 4a). On the four Arabidopsis training atlases, scPlantAnnotate reproduced the published cell-type labels for 84-99% of cells and scPlantLLM for 55-87%, compared with 26-56% for classical transfer methods evaluated without the target dataset in their reference. On the 2025 dataset with published cell-type labels, scPlantAnnotate matched 64% of the published labels and scPlantLLM matched 70%. These values were comparable to classical transfer (61-74%) and marker-based annotation (69%). Experimental agreement was similar across the training atlases and the 2025 dataset. On the training atlases and the 2025 dataset, scPlantAnnotate scored 0.56-0.59 and 0.60, respectively. scPlantLLM scored 0.57-0.59 and 0.59, respectively. Thus, greater reproduction of training-atlas labels was not accompanied by a comparable increase in agreement with the experimental reference.

**Figure 4.**
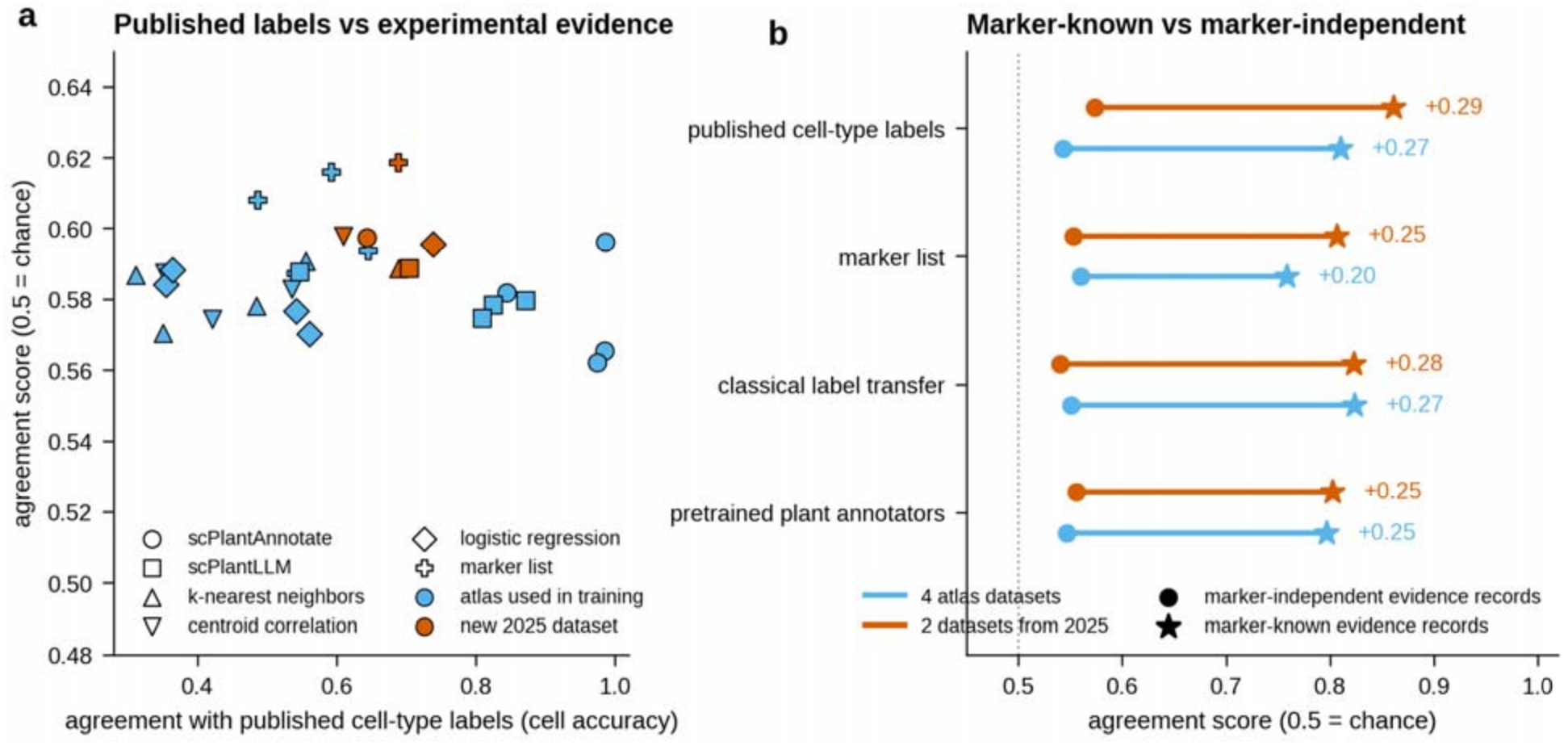
Agreement with published cell-type labels and experimental evidence. (**a**) Cell-level agreement with published cell-type labels plotted against the experimental agreement score for Arabidopsis datasets with deposited labels. Symbols distinguish methods, and colors distinguish the atlases used in training from the 2025 dataset. (**b**) Experimental agreement for marker-known evidence records (stars) and marker-independent evidence records (circles), grouped by annotation category and shown separately for four atlas datasets and two 2025 datasets. Numeric labels indicate the score difference. Marker-known evidence records match the high-confidence PlantscRNAdb list for the same or a directly related Plant Ontology term.

Rice and maize comparisons were constrained by reference coverage. Their root reference contained 50 and 25 genes, respectively, compared with 497 for Arabidopsis. The 36 same-species rice and maize annotations scored 0.46-0.64. Five of 24 rice annotations and none of the 12 maize annotations exceeded their random-label controls (Table 1). Label-swap controls also showed lower sensitivity in these species. Among swaps that changed the score, the median share that lowered agreement was 84% for Arabidopsis annotations, compared with 61% for rice and 62% for maize (Supplementary Figure 1a). Method comparisons varied by dataset: the rice scPlantLLM model scored 0.61 compared with 0.55 for the published cell-type labels in one dataset, but 0.53 compared with 0.64 in another. Broader reference coverage is needed to distinguish method differences from sensitivity to the small sets of available genes.

### 3.3 Agreement is higher for gene-cell-type pairs listed in marker resources

Overall agreement differed substantially according to representation in the selected marker resource. We classified an evidence record as marker-known if the high-confidence PlantscRNAdb list identified the gene as a marker for the same or a directly related Plant Ontology term. All other evidence records were marker-independent under this definition. This classification depends on the selected list, and exposure through other sources or training data remains uncertain. Of 51 marker-known Arabidopsis genes in the key, 31 were scored in root datasets. Across all same-species annotations of six Arabidopsis datasets, marker-known evidence records achieved mean agreement scores of 0.81 and marker-independent evidence records 0.55 on the 0-1 scale, a difference of +0.26 (95% confidence interval, 0.20-0.32). A gene can be listed as a marker for one cell type and have localization evidence in other cell types for which it is not listed. Marker status therefore describes a gene-cell-type pair rather than the gene alone. Of the 1,100 scored pairs, 36 were marker-known and 1,064 were marker-independent. Of the 499 scored genes, 31 had marker-known pairs, 490 had marker-independent pairs, and 22 had both. To check that these 22 shared genes do not account for the difference, we repeated the comparison in two ways. After excluding the shared genes, the mean agreement scores (0-1 scale) were 0.76 for the marker-known group (9 genes) and 0.55 for the marker-independent group (468 genes), a difference of +0.21 (95% confidence interval, 0.08-0.31). When every gene with a marker-known pair was assigned to the marker-known group only, the mean agreement scores were 0.71 (31 genes) and 0.55 (468 genes), a difference of +0.16 (95% confidence interval, 0.12-0.22). Across the four Arabidopsis atlas datasets, the marker-associated differences in mean agreement score between marker-known and marker-independent evidence records (on the 0-1 scale) were +0.25 for pretrained plant annotators (95% confidence interval, 0.19-0.30), +0.27 for classical transfer (0.19-0.34), +0.20 for the marker list (0.12-0.29), and +0.27 for published cell-type labels (0.19-0.33; Figure 5a). The pattern also occurred in the 2025 datasets (Figure 4b).

**Figure 5.**
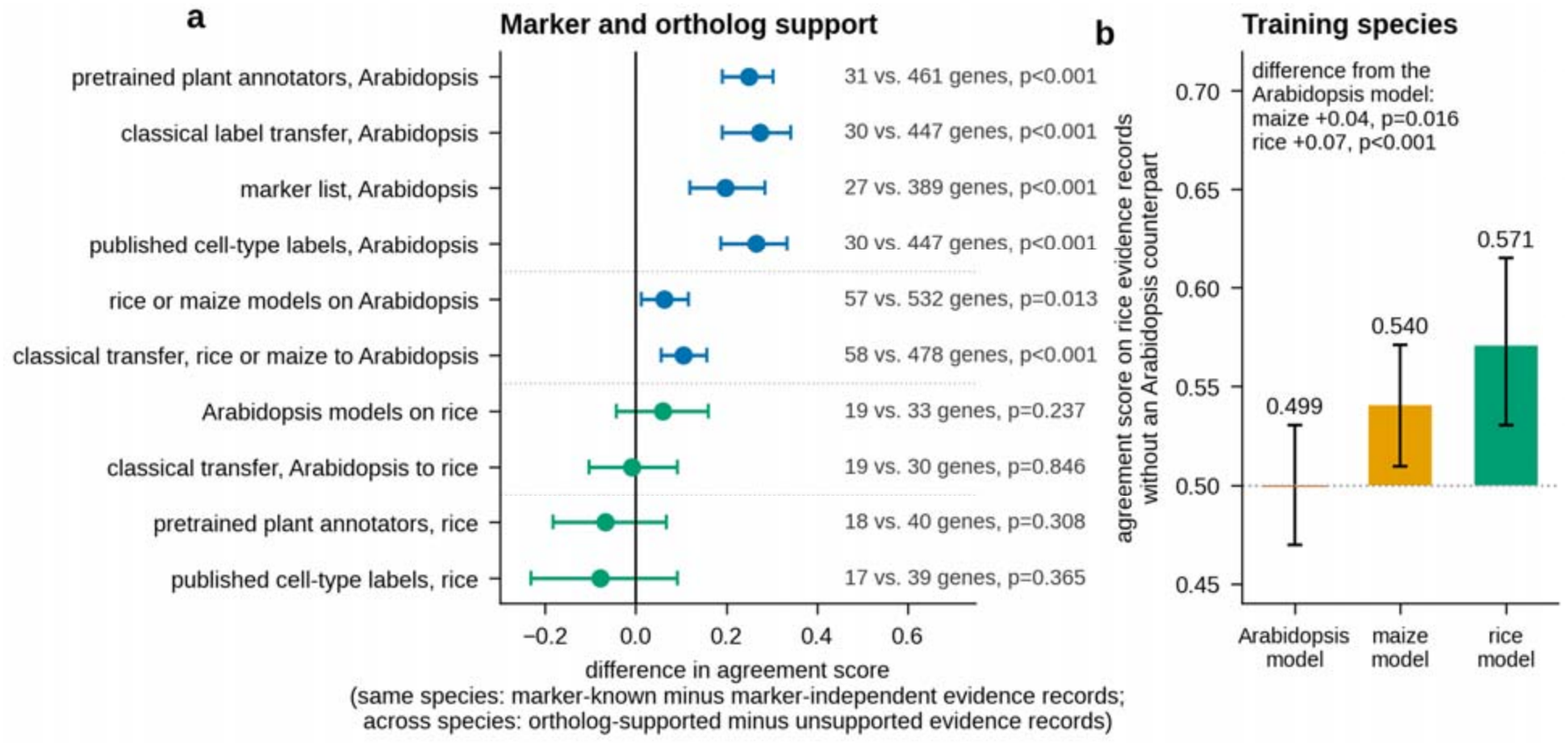
Prior marker knowledge and ortholog support are associated with experimental agreement. (**a**) Differences in gene-averaged scores between marker-known and marker-independent evidence records for same-species annotation, and between ortholog-supported and unsupported evidence records for cross-species annotation. Points summarize scPlantDB datasets, and error bars show 95% confidence intervals from bootstrap resampling of genes. Gene counts and two-sided p-values accompany each comparison. Source-species support means that a marker list or the key includes the corresponding gene in the source species. Exposure during model training remains uncertain. (**b**) Agreement on rice evidence records without an Arabidopsis counterpart for pretrained plant annotators with Arabidopsis, maize, or rice models, across three rice datasets. Groups contain 33-43 genes, and error bars show 95% confidence intervals from bootstrap resampling of genes.

The cause of the marker-associated difference remains unresolved. Possible explanations include the use of known markers to assign atlas labels and the possibility that marker expression is more restricted to specific types or easier to detect. The same pattern appeared for published cell-type labels and for the marker-list method, so training of the pretrained plant annotators cannot explain the full pattern. Using the full PlantscRNAdb list reduced the score for the marker-independent group. The marker-known and marker-independent groups scored 0.72 and 0.51, respectively, with 172 genes in the marker-known group, 443 in the marker-independent group, and 116 in both (0.72 vs. 0.51 when the shared genes are excluded; 56 vs. 327 genes), and marker-independent scores ranged from 0.50 to 0.51 across annotation categories (Supplementary Table 6; Supplementary Data 5). Only one reference entry came directly from the 12 evaluated atlas papers, although overlap through other publications remains possible.

Cross-species agreement was also associated with documented support in the source species. On the four Arabidopsis atlas datasets, pretrained plant annotators with rice or maize models scored 0.60 for evidence records whose genes had an ortholog supported by a marker or key evidence record in the source species. The same models scored 0.54 for evidence records without that support (difference, +0.063; 95% confidence interval, 0.012-0.117; p=0.013; 57 vs. 532 genes; Figure 5a). Classical transfer from rice or maize showed a difference of +0.105 (0.055-0.157). An alternative aggregation using all six Arabidopsis datasets also showed higher agreement for ortholog-supported evidence records (Supplementary Table 3). Transfer from Arabidopsis to rice showed a difference of +0.060 across only 19 shared genes, with an interval consistent with no difference (p=0.24).

For rice evidence records lacking an Arabidopsis counterpart, agreement also varied by the species used to train the model (Figure 5b). The Arabidopsis-trained models scored 0.499 on this subset (33 genes), compared with 0.540 for maize-trained models and 0.571 for rice-trained models. Differences relative to Arabidopsis-trained models were +0.041 for maize (95% confidence interval, 0.007-0.080; p=0.016) and +0.071 for rice (0.031-0.117; p<0.001). These results are consistent with limitations in cross-species transfer. The contributions of evolutionary distance, training data, and model coverage remain unresolved.

### 3.4 Agreement varies with assay type, spatial resolution, and cell identity

Experimental agreement varied by assay (Figure 6a). For marker-independent evidence records in Arabidopsis roots, evidence from in-situ hybridization had a mean agreement score of 0.75, compared with 0.60 for immunolocalization, 0.57 for protein fusions, 0.56 for promoter-GUS reporters, and 0.54 for fluorescent promoter reporters (Supplementary Data 6). The difference between in-situ hybridization and promoter-reporter evidence was +0.21 (95% confidence interval, 0.08-0.30; p=0.001). The in-situ hybridization group contained 14 genes from 12 papers and included a high proportion of vascular and root-cap cell types; the promoter-reporter group contained 265 genes from 179 papers. Higher agreement for in-situ hybridization was observed in all nine cell types with at least five gene-by-cluster values per assay group, including xylem (0.97 vs. 0.67) and pericycle (0.73 vs. 0.51; mean difference, +0.17; Figure 6b). For genes measured both by in-situ hybridization and by a fluorescent promoter reporter (9 genes) or a protein fusion (7 genes), the differences were smaller (+0.05 and +0.07) and statistically inconclusive.

**Figure 6.**
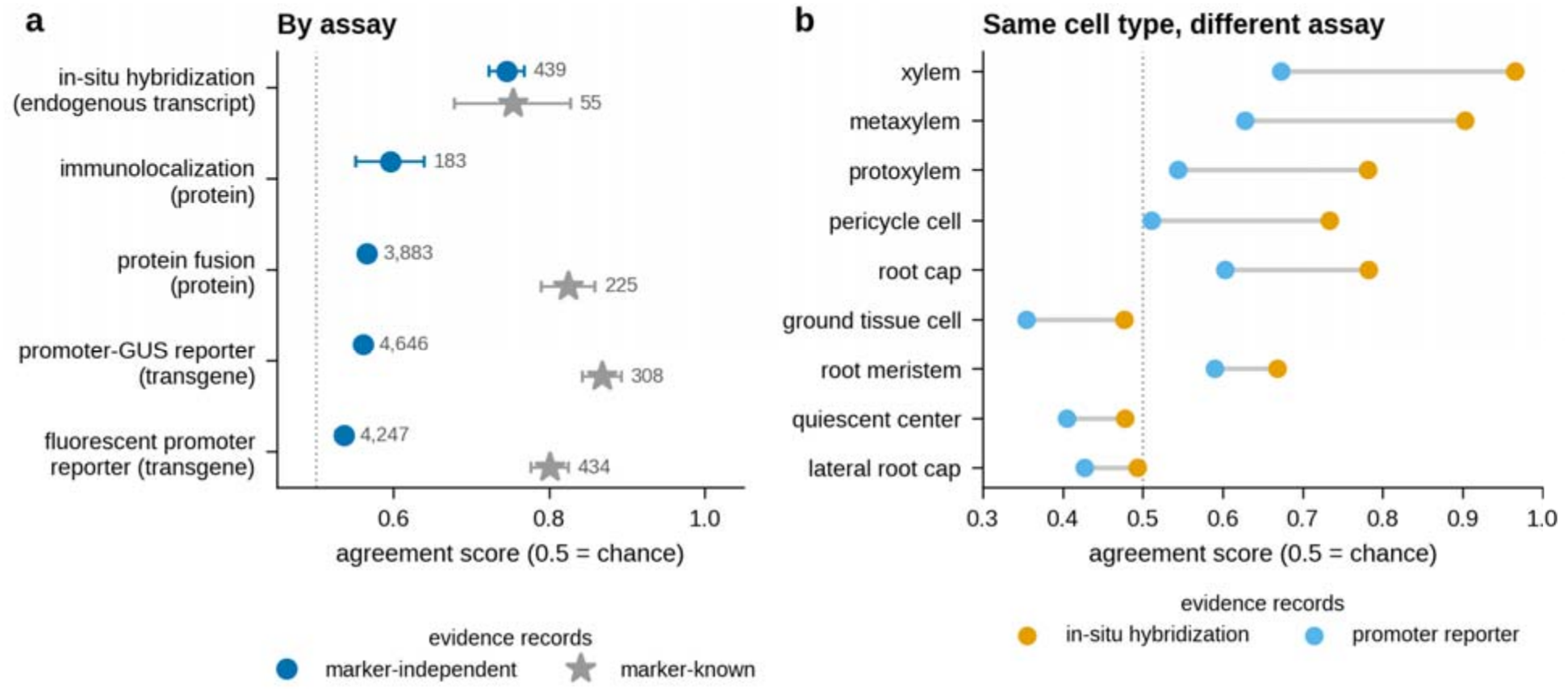
Assay type and agreement with labeled expression profiles. All analyses pool same-species Arabidopsis root annotations. (**a**) Scores by assay for marker-independent evidence records (circles) and marker-known evidence records (stars). Numeric labels give the number of scored gene-by-cluster values. A gene can contribute more than one value. (**b**) In-situ hybridization and promoter-reporter scores for marker-independent evidence records in each of the nine cell types with at least five values per assay group. The in-situ group contains 14 genes from 12 papers. These assay-stratified analyses are exploratory.

Differences among assays may reflect both the biological entities measured and the genes selected for studies. Single-cell RNA data measure endogenous transcripts, whereas promoter reporters may omit regulatory elements within or downstream of a gene (Sieburth and Meyerowitz 1997). Tagged proteins can move between cells (Nakajima et al. 2001) or persist after transcript abundance declines. In-situ hybridization studies, for example, may preferentially target genes with strong, spatially restricted expression that is easier to detect in single-cell data. The relative contributions of these factors remain unresolved. Protein-level evidence is the sole support for 20% of key entries, so agreement with transcript-based profiles may be incomplete. Promoter-reporter assays also differ from direct measurements of endogenous transcripts.

Agreement also varied with the spatial resolution of the experimental evidence (Figure 7a; Supplementary Data 7). For evidence records that resolved individual cells, including the quiescent center or initials, agreement was 0.49-0.52 for published cell-type labels, classical transfer, and pretrained plant annotators, compared with 0.60 for the marker list. Agreement for evidence records that resolved cell layers was 0.57-0.58 across categories. Tissue- or developmental-region-level estimates (e.g., broader root meristematic, elongation, or differentiation regions spanning multiple cell layers) were supported by only three to six genes per category and warrant cautious interpretation.

**Figure 7.**
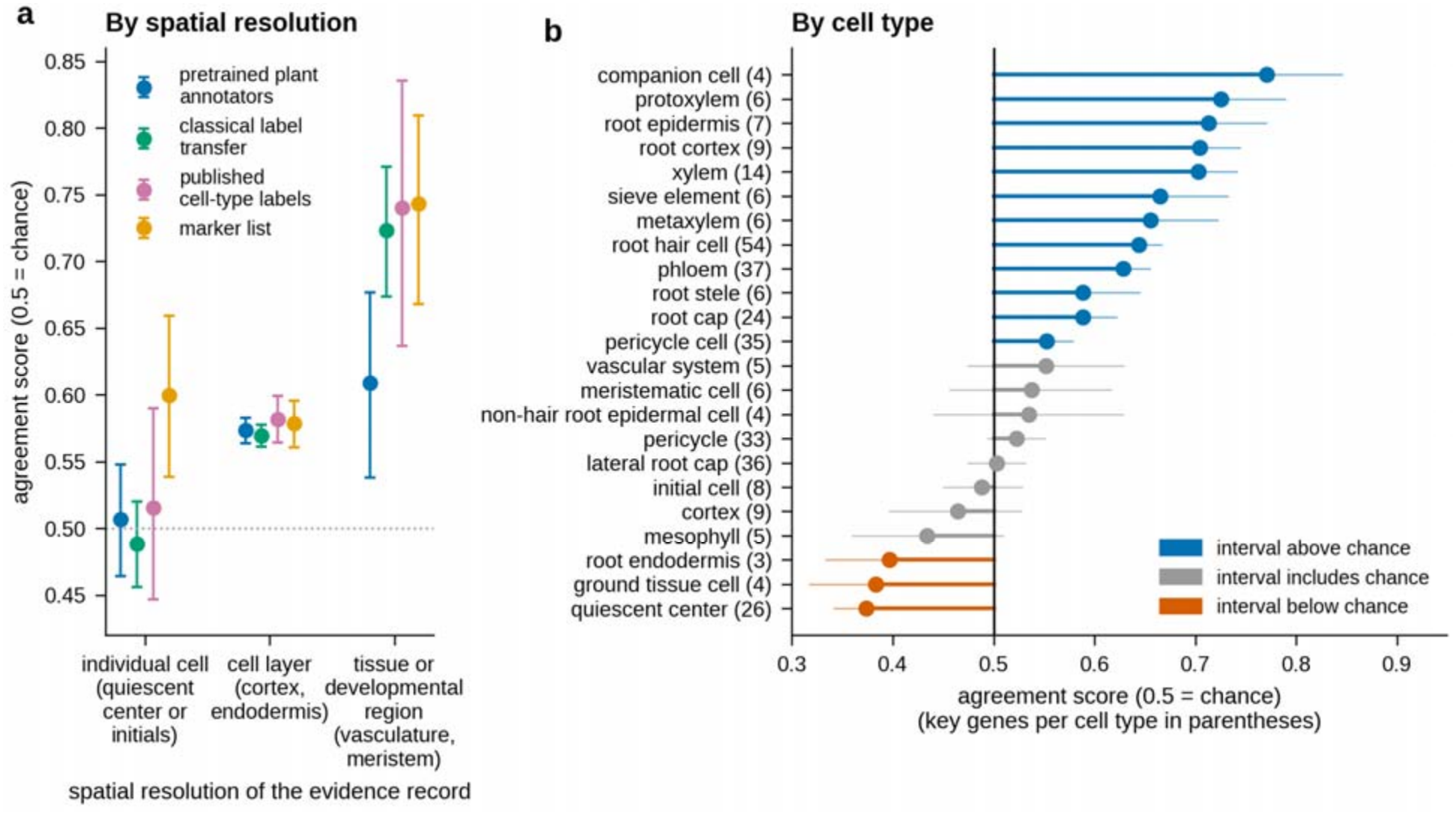
Experimental agreement by spatial resolution and cell identity. (**a**) Scores for individual-cell, cell-layer, and tissue- or developmental-region-level evidence records across same-species Arabidopsis annotation categories. Lines indicate 95% confidence intervals. Tissue- or developmental-region-level groups contain only three to six genes per category. (**b**) Cell-type scores for the two pretrained plant annotators on Arabidopsis roots, limited to identities with at least three key genes. Numbers in parentheses give gene counts. Colors indicate whether 95% confidence intervals from bootstrap resampling of genes lie entirely above, include, or lie entirely below the nominal chance expectation of 0.5. These stratified analyses are exploratory.

Agreement also varied among cell identities (Figure 7b; Supplementary Data 8). For pretrained models applied to Arabidopsis roots, 12 of the 23 cell types supported by at least three key genes had confidence intervals entirely above the nominal chance score of 0.5, including companion cell (0.77), protoxylem (0.73), root epidermis (0.71), root cortex (0.70), xylem (0.70), and root hair cell (0.64). Scores were below chance for the quiescent center (0.37; 95% confidence interval, 0.34-0.41), ground tissue (0.38), and root endodermis (0.40). This contrast provides a concrete biological illustration of how PCTE-Bench aids interpretation of root cell-type annotations. In the *Arabidopsis* root apical meristem, the quiescent center (QC) is a small group of slowly dividing organizer cells that maintain the surrounding stem cell initials through short-range signaling (van den Berg et al. 1997). The QC is characterized by the expression of key regulatory genes, including *WUSCHEL-RELATED HOMEOBOX 5* (*WOX5*), which plays a central role in preserving stem cell identity and meristem function (Sarkar et al. 2007); together, the QC and adjacent initials form the broader stem cell niche. Across five datasets and six annotation methods (including published atlas labels), all 21 pooled profiles broadly labeled stem cell niche scored 0.32-0.49 (below the 0.5 chance expectation) against 60 independent experimental quiescent-center evidence records, whereas profiles explicitly resolved and labeled quiescent center by the marker-list method scored 0.63-0.72. Differences in label resolution, ontology mapping, sensitivity to gene expression, or biological context could explain the discrepancy. A method-specific labeling error should also be considered as a potential cause. Spatial transcript measurements at cellular resolution could help distinguish these possibilities (Nobori et al. 2023; Lee et al. 2025).

### 3.5 Main patterns persist across publication periods, releases, and scoring choices

Publication period was not strongly associated with experimental agreement (Supplementary Figure 3a). For Arabidopsis root annotations from the pretrained plant models, evidence records published before 2023 (2005-2022 in the Arabidopsis root key) scored 0.562 and those published from 2023 onward (2023-2026) scored 0.560 (difference, +0.002; 95% confidence interval, −0.03 to +0.03; 299 vs. 202 genes, some with evidence records in both periods). Restricting the latter group to the 172 genes without an earlier evidence record gave the same result (0.562 vs. 0.562). In other annotation categories, scores differed between the two periods by at most 0.03. Agreement scores were similar across the publication periods tested. Publication dates alone cannot determine which findings were available in model training.

Updating the reference key did not require rerunning the annotation models because stored expression profiles and labels could be rescored directly. Across all 192 annotations, scores changed by −0.002 on average between releases r1 and r2. Within-dataset rank correlations were 0.93-0.99 in Arabidopsis and maize and 0.63-0.84 in rice, consistent with greater sensitivity to reference additions when coverage is limited (Supplementary Figure 3b).

We rescored all 192 annotations with 13 alternative settings that varied the weights for related Plant Ontology terms (Cooper et al. 2013), the minimum number of supporting genes, and the evidence eligible for scoring. Three settings retained too few clusters for interpretation. Across the ten remaining settings, the largest difference between category means stayed within 0.03. Where defined, the marker-associated difference ranged from +0.24 to +0.28. The difference between in-situ hybridization and promoter-reporter evidence ranged from +0.15 to +0.23 (Supplementary Figure 4; Supplementary Table 3; Supplementary Data 3). The marker-status difference was undefined when marker-known evidence records were excluded, leaving nine informative alternatives for that comparison. The ordering of annotation categories was less stable, with the highest-scoring category changing in up to three of the six *Arabidopsis* datasets. Thus, the main differences among evidence groups persisted across the settings that supported each comparison, whereas the relative ordering of annotation approaches was sensitive to scoring choices.

## 4 DISCUSSION

PCTE-Bench organizes published experimental localization evidence into a reproducible reference for evaluating plant cell-type annotations. The reference lets researchers assess agreement with experimental observations separately from the ability to reproduce existing atlas labels. The gene identifier, anatomical term, molecular assay, and source figure recorded for each evidence record allow readers to trace disagreements back to the underlying experiments. This approach responds to recommendations that plant single-cell annotations receive experimental validation and that computational benchmarks use multiple evaluation criteria (Weber et al. 2019; Grones et al. 2024). Its contribution is a reproducible connection between annotated transcriptomic datasets and the localization literature. The accuracy and coverage of that literature reference remain important limits on interpretation.

PCTE-Bench addresses a different task from cell-type annotation models and literature-reasoning benchmarking efforts. Pretrained plant annotators such as scPlantLLM (Cao et al. 2025), a transformer foundation model pretrained on plant single-cell expression atlases, and scPlantAnnotate (Lu et al. 2026), a transformer-based reference annotation framework with species-specific models, are designed to predict cell identities from single-cell expression profiles and have primarily been evaluated by how accurately they reproduce atlas-derived labels across datasets. PCTE-Bench does not replace these annotators; rather, it provides an independent, experiment-grounded benchmark to test whether their predicted labels, as well as those from classical transfer and marker-based methods, agree with wet-lab localization evidence. PCTE-Bench also differs from PlantMarkerBench (Dip et al. 2026), a multi-species literature benchmark spanning *Arabidopsis*, rice, maize, and tomato: whereas PCTE-Bench evaluates whether cell-type annotations of single-cell datasets agree with experimental localization evidence, PlantMarkerBench tests whether language models can correctly interpret and classify literature evidence for gene-cell-type marker relationships. In the mammalian domain, AnnDictionary (Crowley et al. 2025) benchmarks large language model-based cell-type and gene-set annotation using human single-cell datasets such as *Tabula Sapiens*, measuring concordance against established human atlas annotations. Extending evaluation to plants requires accounting for sparser standardized marker sets and greater cross-species divergence, which PCTE-Bench addresses by anchoring evaluation directly to published experimental localization records alongside atlas-label agreement.

Across *Arabidopsis* root datasets, the tested pretrained plant annotators, classical label transfer, marker-based annotation, and published cell-type labels showed modest and similar experimental agreement. The pretrained plant annotators reproduced published cell-type labels more closely on training atlases than on a 2025 dataset, whereas their experimental agreement was similar across those settings. The two comparisons answer different questions and should be reported separately. The category ranking also varied across scoring settings. Evaluations of non-plant single-cell foundation models have likewise shown that advantages over simpler methods depend on the task and evaluation setting (Kedzierska et al. 2025). Our comparisons support task-specific assessment of the tested plant models. Method equivalence and the utility of learned representations for other applications remain open questions.

The biological meaning of the agreement score requires particular care. A positive localization experiment establishes expression in a cell type under the conditions tested but does not necessarily establish that expression is higher there than in every other cell type. PCTE-Bench instead scores the relative rank of expression in the expected profile. A broadly expressed gene can therefore receive a modest score even when both the localization evidence and the labels are correct. For example, a score of 0.58 summarizes relative expression agreement across pooled profiles. It does not estimate the fraction of cells labeled correctly. The choice and granularity of the comparator labels and the coverage of the reference influence the score. Label permutations and deliberate perturbations provide controls. Per-label scores and supporting gene counts help readers evaluate individual annotations. This use of complementary metrics follows general benchmarking guidance (Weber et al. 2019).

Agreement was substantially higher for gene-cell-type pairs represented in the selected marker resource. Several mechanisms could contribute to this pattern. Known markers may have more restricted expression or greater detectability, and they may have been used to assign the atlas labels being evaluated. Because the difference occurred for published labels and marker-based annotation as well as pretrained models, it cannot be explained solely by pretrained-model training. Conversely, absence from the selected marker list does not establish that a finding was unknown or unavailable during training. Comparisons matched for expression abundance, detection frequency, cell identity, and assay could help distinguish these explanations. Independently reviewed evidence held out from marker selection and model development would provide a stronger test of generalization.

Cross-species comparisons introduce a further distinction between conservation of cell identity and conservation of an individual gene’s localization. Comparative plant studies document both conservation of cell-type programs and evolutionary changes in the deployment of particular genes (Kajala et al. 2021; Guillotin et al. 2023; Chau et al. 2025). Orthology therefore provides a useful starting point for annotation transfer but cannot by itself guarantee conservation of the spatial expression pattern being scored. Higher agreement for evidence records with source-species support is consistent with this constraint, although differences in training coverage and ortholog mapping remain alternative explanations. The limited gene coverage of the rice and maize root keys and the score’s weaker response to label perturbation limit conclusions about crop annotations. Although high-resolution root single-cell or single-nucleus atlases are also publicly available for other species, including tomato (Canto-Pastor et al. 2024), soybean (Cervantes-Perez et al. 2024), and *Medicago truncatula* (Cervantes-Perez et al. 2022), the present analysis focused on *Arabidopsis*, rice, and maize roots for three practical reasons: reference coverage, method comparability, and annotation alignment. First, *Arabidopsis*, rice, and maize account for the largest species-specific localization coverage in the current PCTE-Bench key, whereas tomato (104 entries across all organs) and legumes currently have too few root localization records to support stable scoring. Second, these three species form the shared set supported by author-released pretrained models in both scPlantLLM and scPlantAnnotate and by multiple harmonized root atlases in scPlantDB, enabling parallel same-species classical transfer and cross-species benchmarking. Third, their root atlases provide comparable cell-layer annotation resolution mappable to shared Plant Ontology terms, whereas lineage-specific root structures such as legume root nodules require additional ontology alignment and targeted localization curation. Additional crop-specific localization evidence is needed before these results can distinguish limitations of annotation transfer from limitations of the reference.

Differences in agreement across assays emphasize the importance of recording what each experiment measures. Endogenous transcripts, promoter reporters, and proteins can have distinct spatial distributions and persistence. An upstream promoter alone may incompletely reproduce endogenous transcription, as shown by the intragenic regulatory sequences required for normal AGAMOUS reporter expression (Sieburth and Meyerowitz 1997). Conversely, movement of SHORT-ROOT protein beyond its transcriptional domain demonstrates that protein localization can differ from transcript localization (Nakajima et al. 2001). Such differences can reflect the biology of the measured entities and should be considered when interpreting annotation disagreements. Endogenous RNA localization is more directly comparable with RNA-sequencing profiles. The higher agreement for in-situ hybridization is difficult to attribute to the assay itself. The in-situ hybridization group contained only 14 genes. Gene sets differed between assays, and comparisons restricted to the few genes measured by both assay types were inconclusive.

The contrast between stem cell niche labels and quiescent-center evidence illustrates how anatomical resolution can influence interpretation. A population encompassing several neighboring identities may dilute expression restricted to a small subpopulation. Plant Ontology provides a shared anatomical vocabulary (Cooper et al. 2013), but ontology mapping cannot make differently resolved populations biologically equivalent. More generally, reference atlases must accommodate hierarchical identities and transitional states rather than assume a single fixed resolution (Lahnemann et al. 2020). Because each PCTE-Bench evidence record links directly to the underlying gene, assay, and published figure, biologists can trace such low-scoring labels to resolution limits or misannotation, helping to avoid reading niche-wide expression as quiescent-center-specific regulation and to guide targeted subclustering. Cellular-resolution spatial methods (Nobori et al. 2023; Lee et al. 2025) could test whether the relevant transcripts occupy quiescent-center cells, adjacent initials, or a broader domain in matched material.

Differences in sample context may also contribute to disagreement. Developmental stage, growth conditions, and cell or nucleus isolation can affect expression profiles, as noted in plant single-cell guidelines (Grones et al. 2024). Single-nucleus profiling provides access to Arabidopsis root expression without requiring intact protoplasts (Farmer et al. 2021) but measures a different RNA compartment from whole-cell sequencing. As a result, transcript detectability may differ between whole-cell and single-nucleus RNA sequencing and between earlier localization experiments and later atlases. Future releases could record developmental stage and treatment more systematically and prioritize comparisons matched for biological context and measured entity. The source links already retained by PCTE-Bench provide a basis for this refinement.

Reference validation is a central priority. Verbatim matching establishes the textual source of an extracted statement, but it does not verify the gene-cell-type relationship inferred from it. Independent review of a representative sample of final records, including the supporting figures and legends, is needed to quantify extraction and mapping accuracy. Errors may be unevenly distributed across assays, species, and evidence groups, potentially affecting comparisons differently.

Other limitations arise from the distribution of available evidence and the design of the evaluation. The key predominantly documents presence (97.3% of entries); few document absence (2.7%). Missing gene-cell-type combinations therefore represent unknown expression status rather than negative evidence. Coverage is concentrated in Arabidopsis roots, and all evaluated transcriptomic datasets are from roots. Publication and open-access selection may favor well-studied genes and accessible assays. Pooling expression by label can hide differences among cells assigned the same label. The pretrained annotation group includes two models, scPlantLLM and scPlantAnnotate. We applied no correction for multiple testing, and several groups contained few genes. Sensitivity analyses support the reported broad patterns within these choices, while targeted experiments and broader sampling are needed to assess their generality.

PCTE-Bench may also help evaluate the adaptation of next-generation predictive cellular foundation models to plants. Recently, Google DeepMind released CellGemma (google/cellgemma-e4b) (Wang et al. 2026), an open-weight foundation model built on the Gemma 4 E4B architecture (∼4.5 billion effective parameters) that predicts human transcriptional responses to genetic, chemical, and signaling perturbations. Distinct from general single-cell foundation models such as scGPT (Cui et al. 2024) and plant DNA or RNA sequence foundation models such as AgroNT (Mendoza-Revilla et al. 2024), PlantRNA-FM (Yu et al. 2024), and PlantCAD2 (Zhai et al. 2026), CellGemma introduces three architectural innovations that may be relevant for plant cellular modeling: a gene-native vocabulary (∼20,000 dedicated human protein-coding gene tokens) that represents cells as ordered gene-expression sequences without fragmenting gene symbols; residual mean-shift prediction, which focuses model capacity on perturbation-specific transcriptional shifts beyond generic background or stress signatures; and a two-stage ExpressionDecoder that maps ranked residual gene tokens back into continuous post-perturbation expression profiles (Wang et al. 2026). Adapting such models to plants will likely need plant gene vocabularies and well-resolved cell identities; PCTE-Bench can help evaluate them.

Versioning allows reference expansion while preserving reproducibility. Stored labels and expression profiles can be rescored without rerunning annotation models, and earlier releases remain available for comparison.. To ensure that plant biologists and method developers can readily apply PCTE-Bench, the current versioned reference key, scoring package, and interactive web browser will be openly accessible via the public web portal (https://fair.ornl.gov/BioDesign/PCTE) and archived repository (repository URL and persistent DOI provided in Data Availability and Code Availability upon publication). Future releases will prioritize broader species and organ coverage, explicit absence observations, and independently reviewed localization records. Researchers can inspect low-scoring labels gene by gene, check whether assays and samples are comparable, and select unresolved discrepancies for spatial validation. Prospective evaluation on newly established experimental findings, following the time-separated designs used in protein-function prediction challenges, could further test generalization (Radivojac et al. 2013; Zhou et al. 2019). Training exposure remains uncertain when only a publication date is available. Maintaining stable identifiers, accessible provenance, and documented release histories would support the reuse goals of the FAIR principles (Wilkinson et al. 2016). As coverage and independent validation expand, PCTE-Bench can strengthen the experimental basis for evaluating plant cell-type annotations. This foundation will become increasingly important as plant cellular models move from describing expression patterns toward predicting cellular responses, where interpreting predictions requires confidence in the identities of the cells being modeled.

## DATA AVAILABILITY

The release bundle contains reference releases r1-2026 and r2-2026-11, excluded evidence records with reasons for exclusion, labels for all 192 annotations, score files, and source data for the figures. The PCTE-Bench web portal is available at https://fair.ornl.gov/BioDesign/PCTE.

## CODE AVAILABILITY

The PCTE-Bench code, including the evidence-extraction pipeline and its prompts, the pctebench scoring package, and the scripts for the annotation runs and analyses, is available at https://github.com/khanaliyawar4/PCTE-Bench.

## USE OF AI TOOLS

We used Qwen3.8-27B to screen the pilot-search results and extract localization statements. The project AI assistant also performed the preliminary assessment of 40 unfiltered Grade A evidence records. Materials and Methods and Results describe these uses.

## AUTHOR CONTRIBUTIONS

**Khan A. Yawar**: conceptualization, data curation, website development, methodology, and writing − original draft, with assistance from generative AI tools (see Declaration of generative AI in the manuscript preparation process). Stanton Martin: website development and writing − review and editing. **Miaomiao Li**, **Paul E. Abraham**, **David J. Weston**, and **Gerald A. Tuskan**: writing − review and editing. **Xiaohan Yang**: conceptualization, supervision, and writing − review and editing.

## FUNDING INFORMATION

This work was supported by the Center for Bioenergy Innovation through the U.S. Department of Energy, Office of Science, Biological and Environmental Research, under Contract No. ERKP886. Oak Ridge National Laboratory is managed by UT-Battelle, LLC for the U.S. Department of Energy under Contract No. DE-AC05-00OR22725.

## CONFLICT OF INTEREST STATEMENT

The authors declare no competing interests.

## CONSENT FOR PUBLICATION

All listed authors approved the manuscript and agreed to authorship and submission for publication.

## DECLARATION OF GENERATIVE AI IN THE MANUSCRIPT PREPARATION PROCESS

During the preparation of this work, the authors used generative AI to improve the clarity, readability, grammar, and overall presentation of the manuscript. All AI-generated suggestions were carefully reviewed, edited, and validated by the authors. The authors take full responsibility for the content of the published article.

## Notes

https://fair.ornl.gov/BioDesign/PCTE

### Competing Interest Statement

The authors have declared no competing interest.

