## Supplementary Information for "PCTE-Bench provides an experimental reference for evaluating plant cell-type annotations"

**Contents**:

Supplementary Figures 1–4.

Supplementary Tables 1–6.

Supplementary Methods.

Supplementary Data 1–8 descriptions.

Supplementary References.

### Supplementary Figures

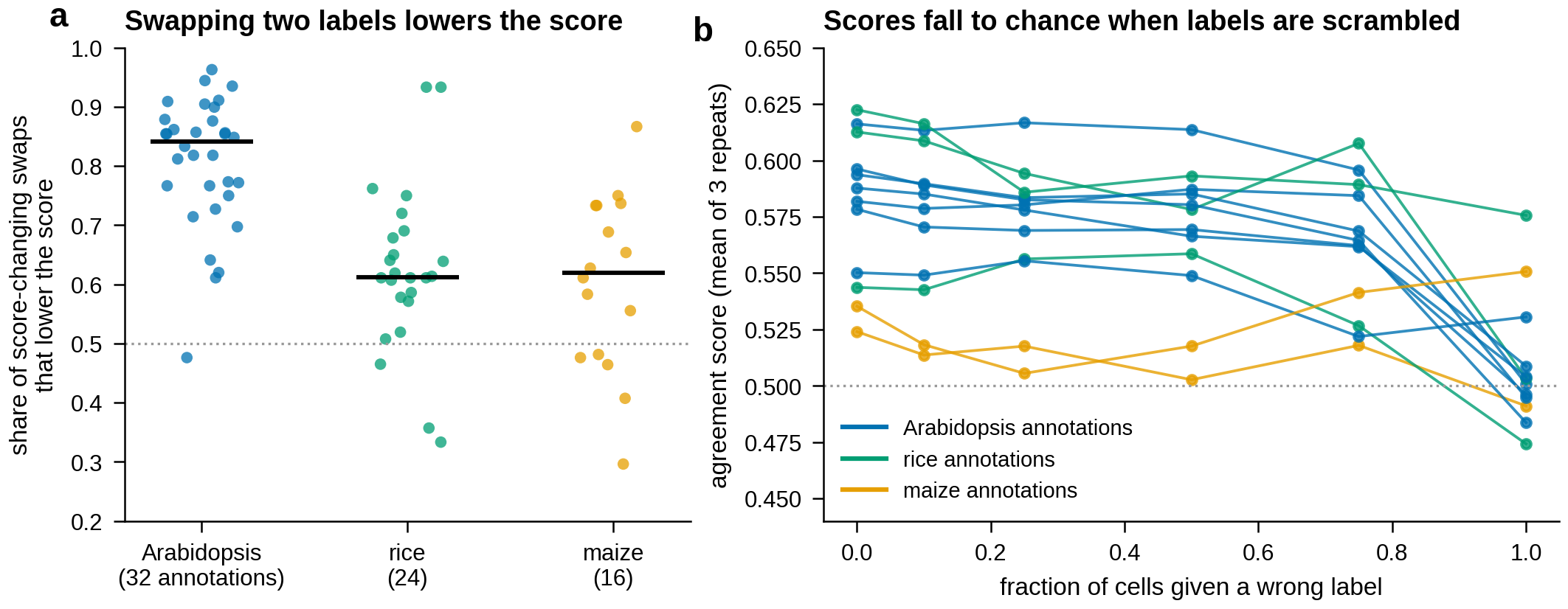

**Supplementary Figure 1. Effect of deliberately changing cell-type labels on the agreement score (release r1)**. (**a**) For each annotation, the labels of every pair of clusters were swapped, one pair at a time, and the annotation was scored again. Each point represents one annotation and shows the proportion of score-changing swaps that lowered agreement. Black bars show the median for each species. (**b**) Agreement score as a growing share of cells was given a wrong label. Each line is one annotation (mean of three random repeats). Scores generally approached the nominal chance value of 0.5 (on the unitless 0–1 rank scale) as more labels were changed, although individual lines could rise at some steps.

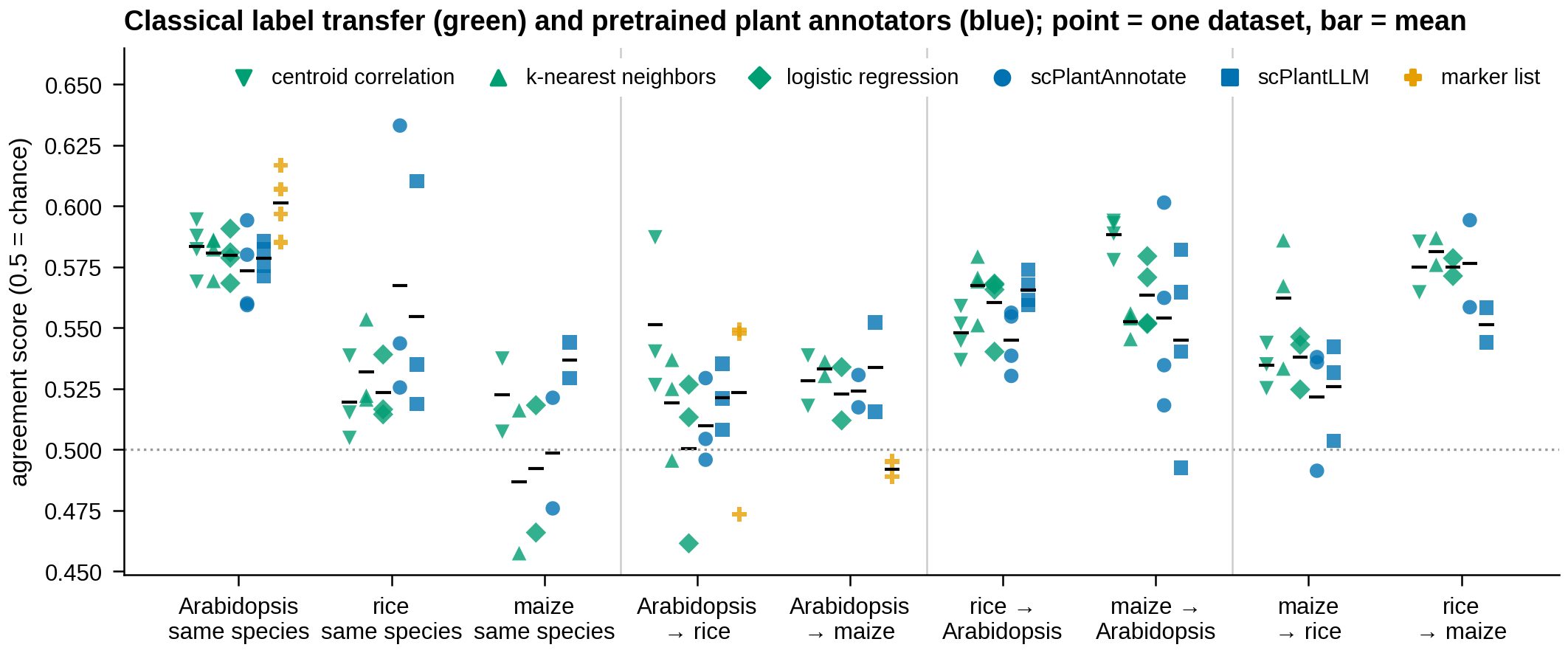

**Supplementary Figure 2. Agreement score of each annotation method within and across species**. Each point represents one scPlantDB (He et al. 2024) dataset. Symbols identify methods, and short black bars show method means. Each group on the horizontal axis names the species of the model, reference, or marker list first and the species of the dataset second: “Arabidopsis → rice”, for example, is an Arabidopsis model or reference applied to rice data, and “same species” means that both come from the same species. Green, classical label transfer; blue, the pretrained plant annotators scPlantAnnotate (Lu et al. 2026) and scPlantLLM (Cao et al. 2025); orange, the Arabidopsis marker list, shown where it was used. The dotted line marks 0.5, the value expected by chance.

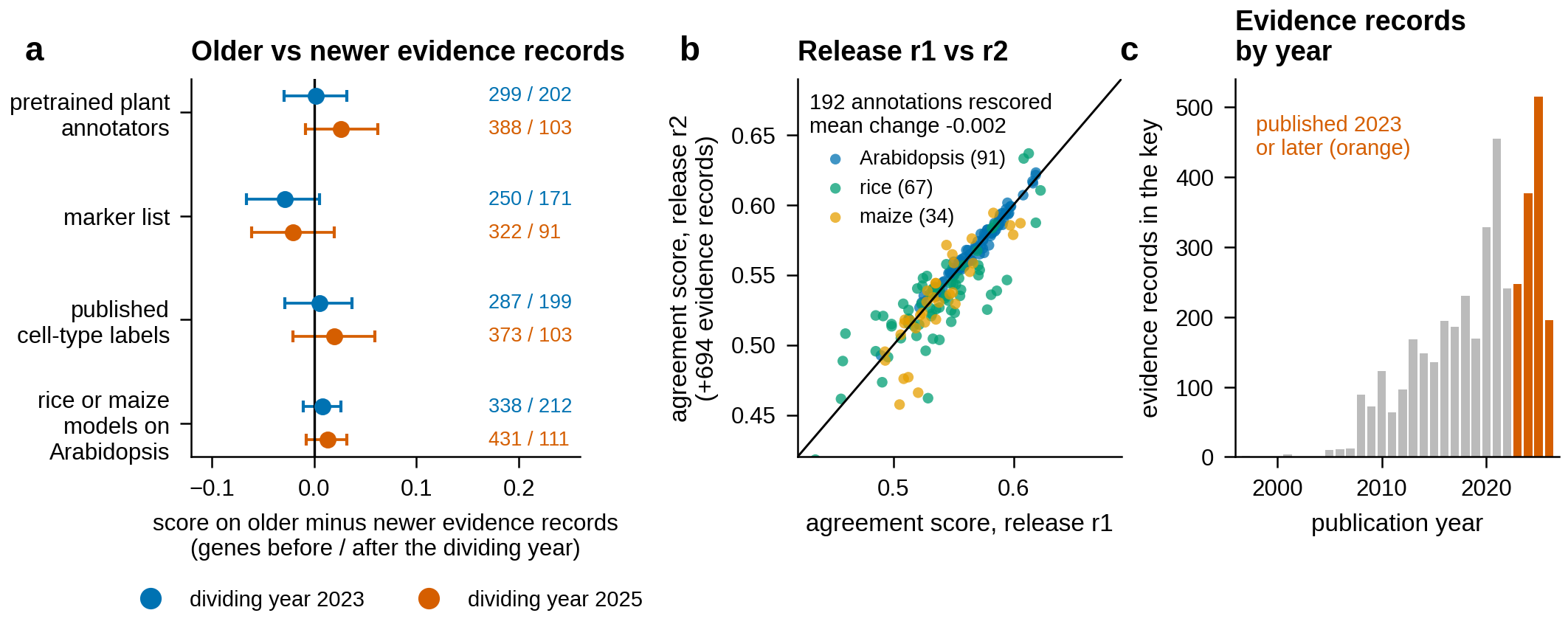

**Supplementary Figure 3. Agreement by publication period of the evidence records and by release of the reference**. (**a**) Score on evidence records published before a dividing year minus score on evidence records published in that year or later, for the dividing years 2023 (blue) and 2025 (orange). Values near 0 indicate similar agreement for older and newer evidence records. Rows show three annotation categories on *Arabidopsis* roots and the annotations of Arabidopsis data by rice- or maize-trained models. Numbers give gene counts before and from the dividing year onward. Bars show 95% confidence intervals from bootstrap resampling of genes with replacement. (**b**) Score of each of the 192 annotations with release r1 of the reference (horizontal axis) and with release r2 (vertical axis); colors show the species of the dataset, and the diagonal line marks equal scores. (**c**) Number of evidence records in the key by publication year; evidence records published in 2023 or later are shown in orange.

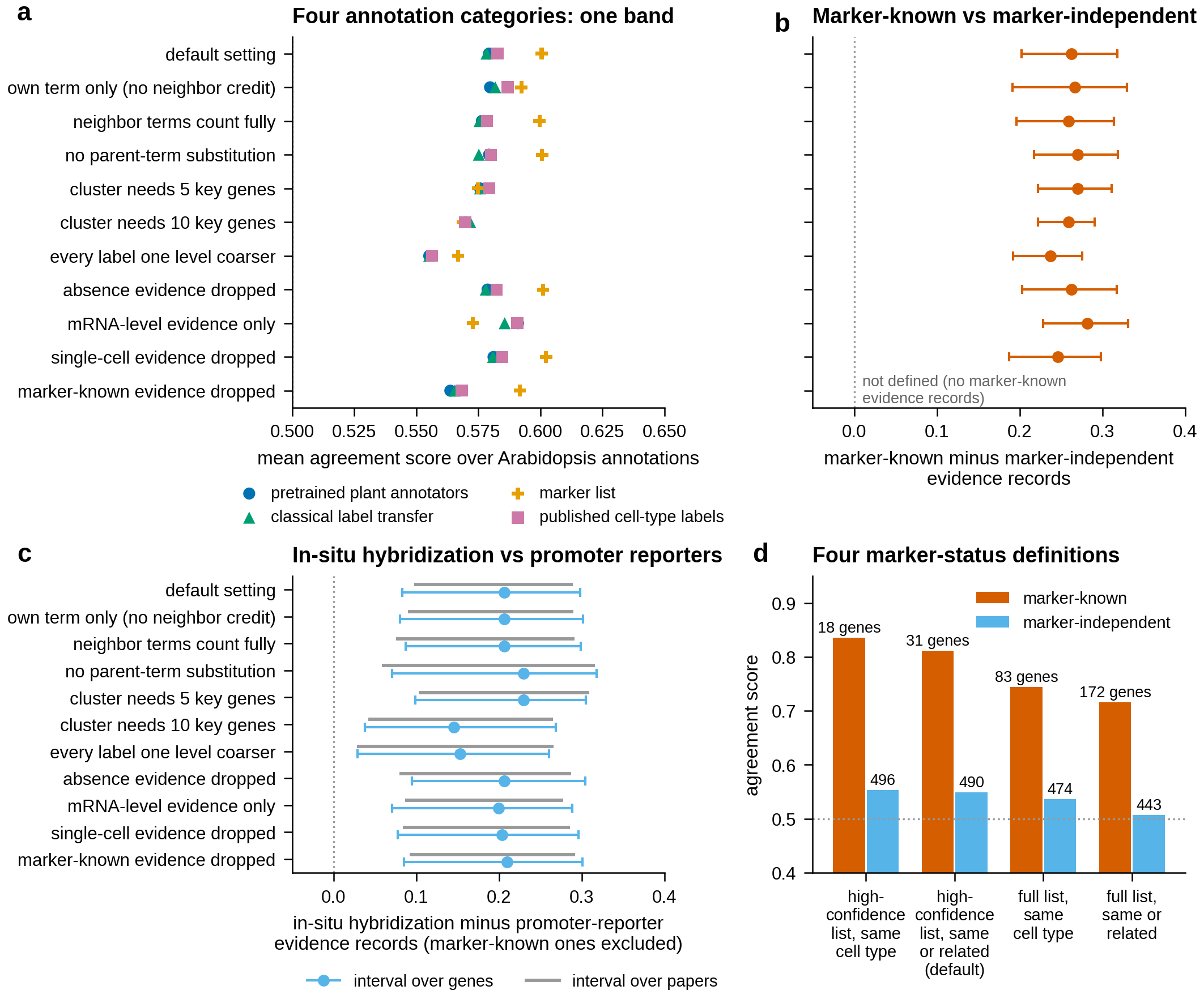

**Supplementary Figure 4. The main results under alternative scoring settings and marker definitions**. Panels a–c show the default scoring setting of the main text and ten alternatives, one per row. The alternatives change the treatment of related Plant Ontology (Cooper et al. 2013) terms and labels, the number of key genes a cluster needs to be scored, or the evidence records included in scoring. Three further settings left too few scored clusters to be informative and are not shown; Supplementary Data 3 lists all settings. (**a**) Mean agreement score of each annotation category over the Arabidopsis annotations. (**b**) Score of marker-known evidence records minus score of marker-independent evidence records, with 95% confidence intervals; the difference cannot be computed when marker-known evidence records are dropped. (**c**) Score of in-situ hybridization evidence records minus score of promoter-reporter evidence records, for marker-independent evidence records, with 95% confidence intervals from resampling genes (blue) or source papers (gray). In b and c, the dotted line marks no difference. (**d**) Scores of marker-known and marker-independent evidence records under four definitions of a marker-known evidence record (Supplementary Table 6); numbers above the bars give the genes in each group, and the dotted line marks 0.5, the value expected by chance.

### Supplementary Tables

**Supplementary Table 1. Grade A evidence records excluded from release r2-2026-11, grouped by the first failed eligibility check**. Each excluded evidence record is counted once, under the first failed check in the order described in Materials and Methods. Supplementary Data 1 lists all 6,193 excluded evidence records and the reason recorded for each.

| **First failed check** | **Distinct evidence records** |
| --- | --- |
| Taxonomy not resolved to genus or a lower rank | 4 |
| No genome identifier | 4,201 |
| No eligible Plant Ontology term for a cell type or tissue | 745 |
| Expression polarity inconsistent with the supporting sentence | 513 |
| Ineligible context: ectopic or transient expression, use of a reporter as a tool, subcellular localization, mutant background, or promoter fragment | 454 |
| Ambiguous assignment of multiple genes in a list linked by “respectively” | 73 |
| No figure or table cited | 203 |
| Total excluded | 6,193 |

**Supplementary Table 2. Root single-cell and single-nucleus datasets**. The table lists the accession, species, selected samples, publication, source, and number of cells or nuclei of each dataset. The “Published cell-type labels” column counts the deposited labels used in the analysis. “None” indicates that the deposited dataset lacked cell-type labels.

| **Accession** | **Species** | **Sample** | **Publication** | **Source** | **Cells or nuclei** | **Published cell-type labels** |
| --- | --- | --- | --- | --- | --- | --- |
| SRP166333 | Arabidopsis | Root tip, protoplasts | (Denyer et al. 2019) | scPlantDB | 16,949 | 14 |
| SRP182008 | Arabidopsis | Root tip, protoplasts | (Zhang et al. 2019) | scPlantDB | 13,514 | 15 |
| SRP273996 | Arabidopsis | Root, protoplasts | (Shahan et al. 2022) | scPlantDB | 10,431 | 15 |
| SRP171040 | Arabidopsis | Root, protoplasts | (Jean-Baptiste et al. 2019) | scPlantDB | 33,956 | 12 |
| GSE262840 | Arabidopsis | Root tip, wild type | (Vukasinovic et al. 2025) | GEO GSE262840 (2025) | 21,817 | 13 |
| GSE261441 | Arabidopsis | Maturing root, nuclei | (Miller et al. 2025) | GEO GSE261441 (2025) | 19,755 | None |
| SRP250946 | rice | Root tip | (Liu et al. 2021) | scPlantDB | 31,139 | 9 |
| SRP309176 | rice | Root tip | (Zhang et al. 2021) | scPlantDB | 47,747 | 13 |
| CRA004082 | rice | Seedling root cells | (Wang et al. 2021) | scPlantDB | 14,347 | 11 |
| GSE251706 | rice | Root, wild type, gel-grown | (Zhu et al. 2025) | GEO GSE251706 (2025) | 7,541 | 12 |
| SRP145013 | maize | Root tip | (Ortiz-Ramirez et al. 2021) | scPlantDB | 40,848 | 9 |
| SRP335180 | maize | Root tip | (Li et al. 2022) | scPlantDB | 5,868 | 13 |

**Supplementary Table 3. How the main findings change under alternative scoring settings**. We rescored all 192 annotations under each setting. The Default column gives the main-text estimate and, where applicable, its 95% confidence interval from bootstrap resampling of genes. The last column gives the range over the ten alternative settings that left enough scored clusters to be informative; nine settings support the marker-status comparison because one setting drops the marker-known evidence records. The rank-correlation row gives the Spearman correlation between the scores of the 192 annotations under each alternative setting and under the default setting (1 means that the annotations are ordered the same way). Estimates are for Arabidopsis roots. The two ortholog-support rows use all six Arabidopsis datasets and the aggregation described in Materials and Methods, whereas Figure 5a uses only the scPlantDB datasets. Supplementary Data 3 gives the estimates for every setting.

| **Finding** | **Default** | **Range across informative alternatives** |
| --- | --- | --- |
| Maximum difference among annotation-category means | 0.022 | 0.003 to 0.028 |
| Marker-known vs. marker-independent evidence records across same-species annotations | +0.26 (0.20 to 0.32) | +0.24 to +0.28; lower interval bound at least 0.19 |
| In-situ hybridization vs. promoter-reporter evidence | +0.21 (0.08 to 0.30) | +0.15 to +0.23; p at most 0.017 |
| Ortholog-supported vs. unsupported evidence records for pretrained plant annotators with rice or maize models applied to Arabidopsis | +0.070 (0.016 to 0.129) | +0.04 to +0.11; p at most 0.024 under nine settings, 0.081 when marker-known evidence records are left out |
| Ortholog-supported vs. unsupported evidence records for classical transfer from rice and maize to Arabidopsis | +0.101 (0.040 to 0.161) | +0.05 to +0.18; p at most 0.030 |
| Rank correlation with default scores across all 192 annotations | - | 0.47 to 1.00; 0.93 or higher under seven settings |
| Arabidopsis datasets with the same highest-scoring annotation category as the default setting (of 6) | - | 3 to 6 |

**Supplementary Table 4. Composition of the reference in each release**. A distinct evidence record is one experimentally documented observation of a gene reported present or absent in one cell type in one publication. An evidence record mapped to two or more Plant Ontology terms gives one entry per term (ontology-expanded entries). Counts are of entries unless the row names distinct evidence records, papers, genes, terms, or taxa.

|  | **r1-2026** | **r2-2026-11** |
| --- | --- | --- |
| Ontology-expanded entries | 3,446 | 4,148 |
| Distinct evidence records | 3,383 | 4,077 |
| Papers | 865 | 979 |
| Genes | 1,234 | 1,418 |
| Plant Ontology terms | 177 | 189 |
| Taxa, including 12 species and Populus | 13 | 13 |
| Entries by taxon: Arabidopsis / rice / maize / tomato / other | 2,741 / 363 / 171 / 57 / 114 | 3,240 / 447 / 240 / 104 / 117 |
| Entries by organ: root / flower / leaf / seed | 1,489 / 523 / 391 / 296 | 1,670 / 801 / 482 / 363 |
| Entries by assay: promoter-GUS reporter / fluorescent promoter reporter / protein fusion / in-situ hybridization / immunolocalization; assays may overlap | 1,050 / 1,120 / 751 / 622 / 106 | 1,336 / 1,273 / 876 / 790 / 125 |
| Entries supported only by protein-level evidence | 725 | 840 |
| Entries reporting absence | 98 | 113 |
| Entries from publications in 2023 or later / 2025 or later | 1,147 / 595 | 1,362 / 732 |

**Supplementary Table 5. Agreement of every scPlantLLM annotation with the experimental reference.** scPlantLLM (Cao et al. 2025) was run with its released Arabidopsis, rice, and maize models on root datasets of the same species and, through one-to-one orthologs, on datasets of the other two species: 34 annotations, 12 within and 22 across species. Values are unitless agreement scores on the 0–1 rank scale; 0.5 is the value expected by chance. “Above shuffled labels” means that the annotation scored higher than at least 191 of 200 runs with randomly shuffled cluster labels (one-sided p<0.05), the criterion of Table 1 and of the asterisks in Figure 3. Figure 3 shows every annotation listed here except the maize model applied to Arabidopsis. Combinations that are not listed were not run. Ten annotations were run a second time with a different random seed; they gave identical scores and are not listed. Supplementary Data 4 gives the p-values and cluster counts.

| **scPlantLLM model** | **Applied to** | **Dataset** | **Accession** | **Agreement score** | **Above shuffled labels** |
| --- | --- | --- | --- | --- | --- |
| Arabidopsis | Arabidopsis | Denyer et al. 2019 | SRP166333 | 0.58 | Yes |
| Arabidopsis | Arabidopsis | Zhang et al. 2019 | SRP182008 | 0.59 | Yes |
| Arabidopsis | Arabidopsis | Shahan et al. 2022 | SRP273996 | 0.57 | Yes |
| Arabidopsis | Arabidopsis | Jean-Baptiste et al. 2019 | SRP171040 | 0.58 | Yes |
| Arabidopsis | Arabidopsis | Vukasinovic et al. 2025 | GSE262840 | 0.59 | Yes |
| Arabidopsis | Arabidopsis | Miller et al. 2025 | GSE261441 | 0.59 | Yes |
| rice | rice | Liu et al. 2021 | SRP250946 | 0.53 | No |
| rice | rice | Zhang et al. 2021 | SRP309176 | 0.61 | Yes |
| rice | rice | Wang et al. 2021 | CRA004082 | 0.52 | No |
| rice | rice | Zhu et al. 2025 | GSE251706 | 0.56 | Yes |
| maize | maize | Ortiz-Ramirez et al. 2021 | SRP145013 | 0.54 | No |
| maize | maize | Li et al. 2022 | SRP335180 | 0.53 | No |
| Arabidopsis | rice | Liu et al. 2021 | SRP250946 | 0.51 | No |
| Arabidopsis | rice | Zhang et al. 2021 | SRP309176 | 0.52 | No |
| Arabidopsis | rice | Wang et al. 2021 | CRA004082 | 0.54 | No |
| Arabidopsis | rice | Zhu et al. 2025 | GSE251706 | 0.56 | Yes |
| Arabidopsis | maize | Ortiz-Ramirez et al. 2021 | SRP145013 | 0.52 | No |
| Arabidopsis | maize | Li et al. 2022 | SRP335180 | 0.55 | No |
| rice | Arabidopsis | Denyer et al. 2019 | SRP166333 | 0.56 | Yes |
| rice | Arabidopsis | Zhang et al. 2019 | SRP182008 | 0.57 | Yes |
| rice | Arabidopsis | Shahan et al. 2022 | SRP273996 | 0.56 | Yes |
| rice | Arabidopsis | Jean-Baptiste et al. 2019 | SRP171040 | 0.57 | Yes |
| rice | Arabidopsis | Vukasinovic et al. 2025 | GSE262840 | 0.56 | Yes |
| rice | Arabidopsis | Miller et al. 2025 | GSE261441 | 0.53 | No |
| maize | Arabidopsis | Denyer et al. 2019 | SRP166333 | 0.56 | Yes |
| maize | Arabidopsis | Zhang et al. 2019 | SRP182008 | 0.49 | No |
| maize | Arabidopsis | Shahan et al. 2022 | SRP273996 | 0.58 | Yes |
| maize | Arabidopsis | Jean-Baptiste et al. 2019 | SRP171040 | 0.54 | No |
| rice | maize | Ortiz-Ramirez et al. 2021 | SRP145013 | 0.54 | No |
| rice | maize | Li et al. 2022 | SRP335180 | 0.56 | No |
| maize | rice | Liu et al. 2021 | SRP250946 | 0.50 | No |
| maize | rice | Zhang et al. 2021 | SRP309176 | 0.54 | No |
| maize | rice | Wang et al. 2021 | CRA004082 | 0.53 | No |
| maize | rice | Zhu et al. 2025 | GSE251706 | 0.46 | No |

**Supplementary Table 6. Agreement for marker-known and marker-independent evidence records under four definitions of a marker-known evidence record**. An evidence record is classified as marker-known when a PlantscRNAdb (Chen et al. 2021) cell-type marker list (genes with cell-type-enriched expression) names its gene for the cell type of the evidence record. The four definitions combine the two PlantscRNAdb lists (“high-confidence” or “full”) with two rules for matching cell types: “same cell type” requires the same Plant Ontology term, and “same or related cell type” also accepts a directly related term. The second row is the definition used in the main text. The analyses pool all same-species annotations on the six Arabidopsis datasets. Marker status applies to a gene in a given cell type, so a gene can have evidence records in both groups, and the two gene counts can add up to more than the number of distinct genes. The Genes in both groups column counts these shared genes. The Other columns refer to marker-independent evidence records. Differences were computed before rounding, and 95% confidence intervals come from resampling genes (bootstrap). The last two columns repeat the comparison after leaving out the shared genes (with the remaining gene counts) and after placing every gene that has a marker-known evidence record in the marker-known group only.

| **Marker-known definition** | **Marker-known genes** | **Marker-known score** | **Other genes** | **Other score** | **Difference and 95% confidence interval** | **Genes in both groups** | **Difference without shared genes (genes)** | **Difference with each gene in one group** |
| --- | --- | --- | --- | --- | --- | --- | --- | --- |
| High-confidence list, same cell type | 18 | 0.84 | 496 | 0.55 | +0.28 (0.20 to 0.35) | 15 | −0.02 (−0.06 to 0.03); 3 vs. 481 | +0.15 (0.09 to 0.23) |
| High-confidence list, same or related cell type | 31 | 0.81 | 490 | 0.55 | +0.26 (0.20 to 0.32) | 22 | +0.21 (0.08 to 0.31); 9 vs. 468 | +0.16 (0.12 to 0.22) |
| Full list, same cell type | 83 | 0.74 | 474 | 0.54 | +0.21 (0.17 to 0.25) | 58 | +0.18 (0.10 to 0.24); 25 vs. 416 | +0.11 (0.08 to 0.14) |
| Full list, same or related cell type | 172 | 0.72 | 443 | 0.51 | +0.21 (0.18 to 0.24) | 116 | +0.21 (0.17 to 0.26); 56 vs. 327 | +0.11 (0.09 to 0.14) |

### Supplementary Methods

#### Evidence grading

We used version 3.6 of the deterministic rules to assign one evidence grade to each extracted record. Only evidence records supported by Grade A evidence proceeded to the seven eligibility checks. An evidence record had to pass every check to enter the reference. Independent assessment is needed to estimate the precision of the retained evidence records.

| **Grade** | **Meaning** |
| --- | --- |
| A | Direct experimental observation in the paper's own plant tissue, using in-situ hybridization, single-molecule or multiplexed imaging, a promoter reporter, a gene or enhancer trap, a protein fusion, or an antibody. The study identifies the cell type by anatomy or by a marker validated in the same species and reports the required controls. The measured entity may be an endogenous transcript, a reporter, or a protein. |
| B | Evidence that otherwise met Grade A criteria but had a missing control, triggered a check flag, or localized expression only to a broad tissue or developmental region spanning multiple cell layers. |
| C | Expression in a heterologous species or transient system, synthetic signaling reporters, or physically isolated cells. |
| D | Localization attributed to earlier work cited by the paper. |
| E | Cell identity inferred computationally, including assignment to a single-cell expression cluster. |
| F | Cell identity dependent on markers from another species. |
| U | Unusable evidence, including missing gene or cell-type identity, subcellular-only localization, retracted papers, preprints, or non-plant organisms. |

Expression from constructs with constitutive promoters, including 35S and ubiquitin promoters, or from overexpression lines was classified as ectopic and was ineligible for grade A. Grade A records based on promoter fragments could still fail the subsequent eligibility check for construct and experimental context. Evidence grades depend on the spatial resolution reported in the study. Eligibility check 3 depends on the Plant Ontology (Cooper et al. 2013) classification of the mapped term. The ontology classifies several cell layers, including epidermis, cortex, endodermis, phloem, and xylem, as tissues. These terms are eligible when the study resolves the relevant cell layer.

#### Extracted record schema

Each record includes the gene name or names and any reported identifier, the cell-type phrase, the species, the assay class, the construct, and the direction of the reported signal (presence, enrichment, absence, or depletion). It also records the basis for identifying the cell type (anatomy reported in the study, a validated marker, a cited publication, or a computational cluster) and the spatial resolution (individual cell, cell layer, tissue, or developmental region spanning multiple cell layers). Figure and panel references, a verbatim supporting sentence, and the source passage document the evidence.

### Supplementary Data

Supplementary Data 1 lists grade A evidence records excluded from the key and the first failed eligibility check for each.

Supplementary Data 2 provides the mapping of cluster labels to Plant Ontology terms.

Supplementary Data 3 gives estimates for the principal findings under each scoring setting.

Supplementary Data 4 reports scores, cluster counts, and permutation test results for all 192 annotations.

Supplementary Data 5 gives scores for marker-known and marker-independent evidence records under four definitions of marker status, by annotation category.

Supplementary Data 6 gives scores by localization assay and marker status.

Supplementary Data 7 gives scores by spatial resolution.

Supplementary Data 8 gives scores by cell type and annotation category.
